# Neural implementation of conceptual convergence in face-to-face dialogue

**DOI:** 10.64898/2026.12.09.767635

**Authors:** Simon Leipold, Jan-Mathijs Schoffelen, Branka Milivojevic, Flavia Arnese, Peter Hagoort, Ivan Toni, Sara Bögels

## Abstract

Human linguistic communication is often framed as an information transfer process where signals are encoded and decoded from a common lexicon. However, this view neglects the referential flexibility and contextual dependency that characterize natural human interaction, where meanings are negotiated on the fly. We investigated the neural mechanisms supporting the resolution of these flexible signal-referent relations during face-to-face dialogue. We quantified individual conceptual, lexical, and neural representations of a set of 16 novel objects in 56 dyads (*N* = 112), before and after they engaged in interactive, multi-modal, face-to-face dialogue to jointly identify each object within the set.

Our results demonstrate that face-to-face dialogue induces robust interpersonal convergence between interlocutors’ representations of the same objects in both conceptual and lexical spaces. This convergence was accompanied by a compression of individual conceptual spaces, as indicated by a significant reduction in the dimensionality of feature-based representations of the objects. Inter-subject representational similarity analysis (IS-RSA) of fMRI data indicated that the right ventromedial prefrontal cortex (vmPFC) tracked this dialogue-driven convergence in the conceptual spaces of the interlocutors. Before dialogue, differences in vmPFC activation patterns mirrored differences in how participants conceived the objects; after dialogue, this correspondence disappeared, with neural representations in this region becoming significantly more similar within interlocutors. These findings suggest that the vmPFC facilitates conceptual coordination by selecting low-dimensional, task-relevant conceptual axes that enable mutual understanding. Our study provides a mechanistic bridge between interactive accounts of communication and neural theories of conceptual representation.

**Significance Statement:** How do two people talking come to mean the same thing by the same words? Most neurocognitive models treat word meanings as stable entries in a collectively shared mental dictionary. We show instead that dialogue actively reshapes meaning. By tracking interlocutors’ conceptual representations of a dialogue’s referents, we show that dialogue compresses individual representational spaces into a shared, lower-dimensional format. We identify the ventromedial prefrontal cortex (vmPFC) as a critical hub for this conceptual reorganization, with neural patterns converging between partners who successfully communicate. The findings move beyond retrieval/transmission accounts of meaning, demonstrating how interlocutors build meaning together by reconfiguring their neural conceptual maps.

## Introduction

Human linguistic communication is often framed in terms of information transfer (Reddy, 1993; Shannon, 1948): signals are encoded by a sender and decoded by a receiver, from a common lexicon (Gaskell, 2007). This framing misses much of what makes human communication work, because interlocutors use signals that are referentially flexible and contextually dependent (Clark, 1985; Dor, 2015; Levinson, 2006; Marti et al., 2023; Sperber & Wilson, 1995). Referential flexibility means that signals do not map reliably onto referents, precluding consistent coding–decoding relations (Christiansen & Chater, 2022). Contextual dependency means that communicators need to construct, on the fly, novel conceptualizations of a signal suited to the current communicative context (Stolk et al., 2016). Here, we ask how the brain resolves these flexible, context-dependent signal–referent relations during natural face-to-face communicative interactions.

Previous empirical work on linguistic meaning has mainly focused on the neuro-cognitive bases of verbal semantic representations (Fernandino et al., 2022; Frisby et al., 2023; Hoffman et al., 2018; Martin, 2016), debating whether those representations arise from statistical co-occurrences among words or from their associations with sensorimotor experience (Anderson et al., 2019; Kauf et al., 2024; Lambon Ralph et al., 2010). This literature has assumed that verbal semantic knowledge in proficient speakers is relatively stable, probing words presented in isolation (Fernandino et al., 2016) or embedded in textual narratives (Deniz et al., 2023; Desbordes et al., 2023; Huth et al., 2012; Pereira et al., 2018). This approach has established that representational distances among lexical items—whether derived from corpora or experiential features—correlate with distances among word-related neural patterns across temporal, frontal, and posterior parietal regions (Fernandino et al., 2016, 2022; Huth et al., 2012, 2016; Kauf et al., 2024). It is also possible to generalize neural responses evoked by semantic features across written and spoken stories (Deniz et al., 2023), as well as across orthographic and pictorial cues (Devereux et al., 2013; Fairhall & Caramazza, 2013). However, neural responses of isolated words do not generalize well to the neural patterns evoked by the same words embedded within sentences or narratives (Deniz et al., 2023). Accordingly, it remains unclear how interlocutors coordinate the referential content of words in dialogue — the natural home of language use—beyond their distributional and experiential semantics (Brennan & Clark, 1996; Clark & Wilkes-Gibbs, 1986; Pickering & Garrod, 2004; Stephens et al., 2010). Here, we hypothesize that speakers coordinate meaning on the fly, according to contextual dependencies idiosyncratic to each dialogue. Assuming that speakers’ conceptual spaces are dynamic, we explore how dialogue coordinates those dynamics. We test the hypothesis that coordination occurs on the latent structure of the interlocutors’ common experience (Bernardi et al., 2020; Mack et al., 2020; Poncelet-Romaneli et al., 2025), beyond surface alignment of the words they exchange.

To probe this coordination, we experimentally amplify referential coordination demands that occur naturally during face-to-face multi-turn dialogue (Clark, 1996; Dor, 2015; Holler & Levinson, 2019). Pairs of participants jointly identified novel objects - unfamiliar composite shapes with no conventional names (Barry et al., 2014) (**Figure 1A**), across repeated rounds of a referential communication game in which neither partner could see the other’s screen (Clark & Wilkes-Gibbs, 1986; Hoetjes et al., 2015; Holler & Wilkin, 2011). Because the objects lack ready labels, they amplify pair-specific negotiations of signal-referent mappings contingent on the dialogue (Casasanto & Lupyan, 2015; Dor, 2015), and evoke different lexical and conceptual representations in different interlocutors (Eijk et al., 2022). Before and after the dialogue, we independently quantify each participant’s lexical and conceptual representations of each referent (Binder et al., 2016; Fernandino et al., 2022) (**Figure 1B)**, to index how dialogue changes the representations of the referents. We distinguished lexical and conceptual facets of each referent given that lexical convergence is considered a surface byproduct of conceptual coordination (Brennan & Clark, 1996; Garrod & Anderson, 1987), whereas communication might reshape the shared space of conceptual distinctions itself (Christiansen & Chater, 2022; Stolk et al., 2022). Accordingly, we also tested whether dialogue induces a reorganization of conceptual structure by estimating changes in the dimensionality of each participant’s conceptual space for the referents (**Figure 1F**) (Gärdenfors, 2000; Hallajian et al., 2025).

**Figure 1.**
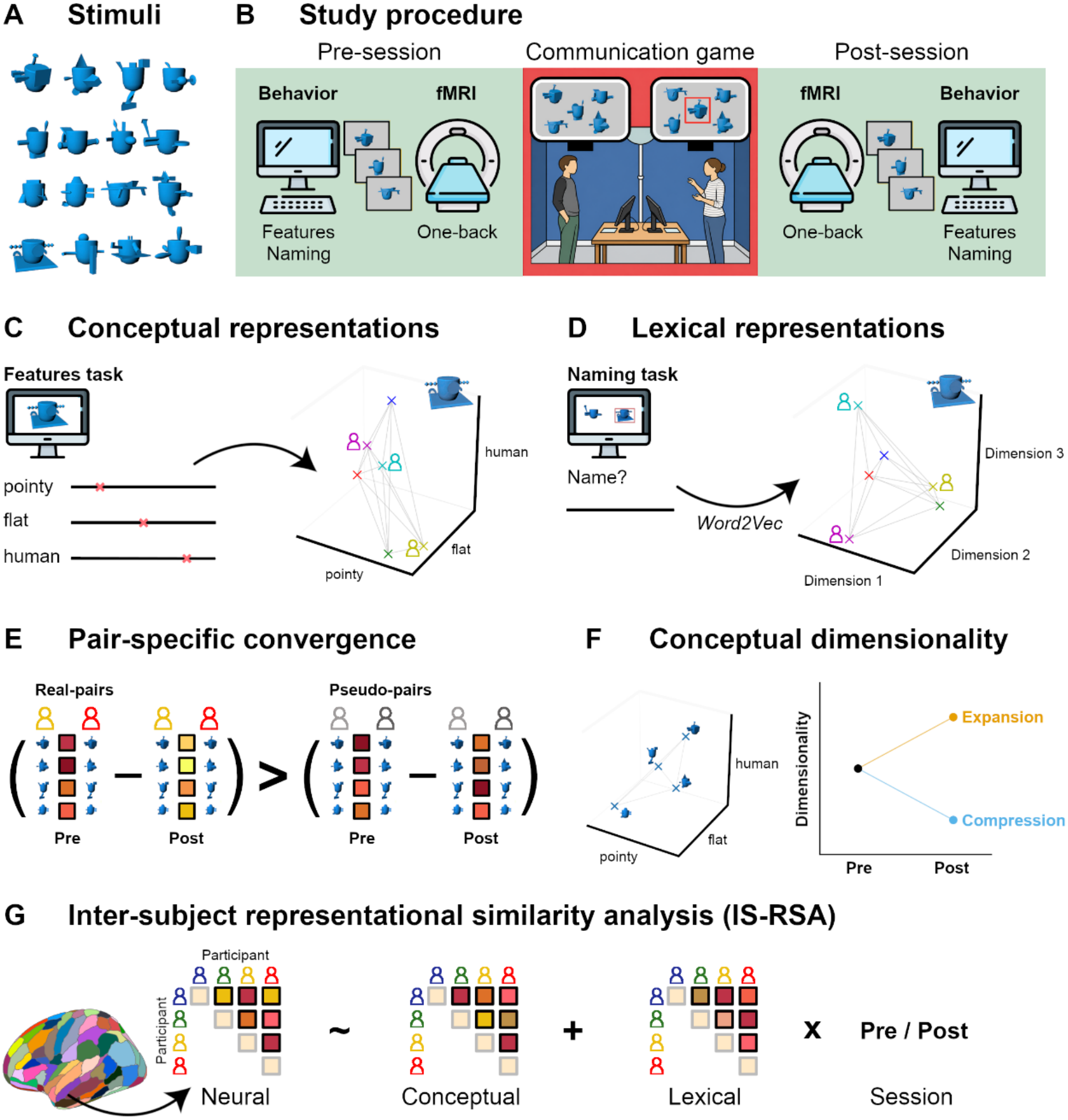
**A)** The stimuli included 16 images of novel objects, consisting of composite geometric figures. **B)** Study procedure: During the pre-session, each participant individually completed a series of tasks: a *Naming* task to quantify lexical representations of the objects, a *Features* task to quantify conceptual representations of the novel objects, and a one-back fMRI task to measure object-related neural representations. This was followed by a pair-based communication game that involved live, face-to-face interaction. Subsequently, the post-session included another set of individual tasks, including a second one-back fMRI task, a Naming task, and a Features task. **C)** Conceptual representations of the novel objects were assessed in a Features task, where participants reported on linear visual analog scales how well each novel object matched 29 different features. This produced a vector of 29 feature scores per novel object. Distances between each pair of vectors were calculated using the Mahalanobis distance. **D)** Lexical representations were quantified using a Naming task. Participants named each novel object using a maximum of three words, which were cross-referenced with a corpus used for *word2vec* analysis, transforming the words into vectors. Distances between these vectors were calculated using Cosine distance. **E)** Convergence in representations: To investigate convergence in conceptual, lexical, and neural representations of novel objects, we assessed whether pairs of participants that interacted (real-pairs) showed a greater decrease in distance of their conceptual, lexical, and neural representations compared to pairs that did not interact (pseudo-pairs). **F)** Dialogue-driven change in dimensionality of conceptual space: we tested whether face-to-face dialogue changed the dimensionality of participants’ conceptual spaces for the novel objects, operationalized as the number of dimensions required to explain the majority of variance in feature-based ratings in the conceptual probe. This measure captures whether interaction led to a compression or expansion of representational space following the communication game. **G)** Inter-subject representational similarity analysis (IS-RSA) was conducted using linear mixed-effects models. These models assessed pre-post changes in the association between participants’ neural and conceptual representations, controlling for changes in lexical representations, by statistically removing the effects of pre-post changes in the lexical labels of the Fribbles.

We isolated dialogue-specific effects by comparing pairs who actually interacted (real-pairs) with pairs who performed the same task but not with each other (pseudo-pairs). The dimensionality of each participant’s conceptual space was operationalized as the number of latent dimensions needed to capture the majority of variance in feature-based ratings of the referents. Neural representations of the objects were measured with fMRI before and after dialogue. We reasoned that if dialogue draws partners’ conceptualizations together, brain regions sensitive to the conceptual relations among objects should change accordingly, independent of any convergence in the words used to name them (Fernandino et al., 2022). Therefore, we searched for object representations showing a dialogue-driven, pair-specific reduction in their conceptual distance, over and above lexical convergence.

## Results

### Study overview

Fifty-six pairs of participants (*N* = 112) played a referential communication game (director-matcher task, with alternating roles) (Clark & Wilkes-Gibbs, 1986) to jointly identify novel objects (**Figure 1A**) (Barry et al., 2014) from sets of 16 objects arranged differently on their screens. Before the game (pre-dialogue) and after the game (post-dialogue), we measured participants’ individual conceptual, lexical, and neural representations of the objects. Conceptual representations of the objects were assessed by asking participants to rate each object on 29 features (*Features task*; **Figure 1C**) (Binder et al., 2016; Fernandino et al., 2022) with pairwise distances computed as Mahalanobis distances, which account for correlations among features. Lexical representations of the objects were quantified by having participants name each object using a maximum of three words (*Naming task*; **Figure 1D**), with distances computed as cosine distances between vector-based representations of the names (Mandera et al., 2017). Neural representations of the objects were measured using fMRI during a one-back task, where each object was presented individually. See **Methods** and **SI Methods** for further details on the procedure and tasks.

### Face-to-face dialogue induces conceptual and lexical convergence

Because the objects have no conventional names, interlocutors must negotiate shared conceptualizations rather than retrieve fixed labels, and repeated coordination within each pair should make those conceptualizations increasingly similar. We tested this by comparing pre- to post-dialogue changes in representational distance between real-pairs and pseudo-pairs (**Figure 1E**). Real-pairs converged in both conceptual and lexical representations, an effect absent in pseudo-pairs (**Figure 2**). Linear mixed-effects models fitted to real-pairs showed a main effect of session for both measures. Conceptual distances from the Features task and lexical distances from the Naming task both decreased from pre- to post-dialogue (Features: *t*(1720) = −8.57, *p* < .001; Naming: *t*(1718) = −21.86, *p* < .001). Non-parametric permutation tests confirmed that these reductions were significantly larger for real pairs than for pseudo-pairs (*p* < .001 for both conceptual and lexical convergence).

**Figure 2.**
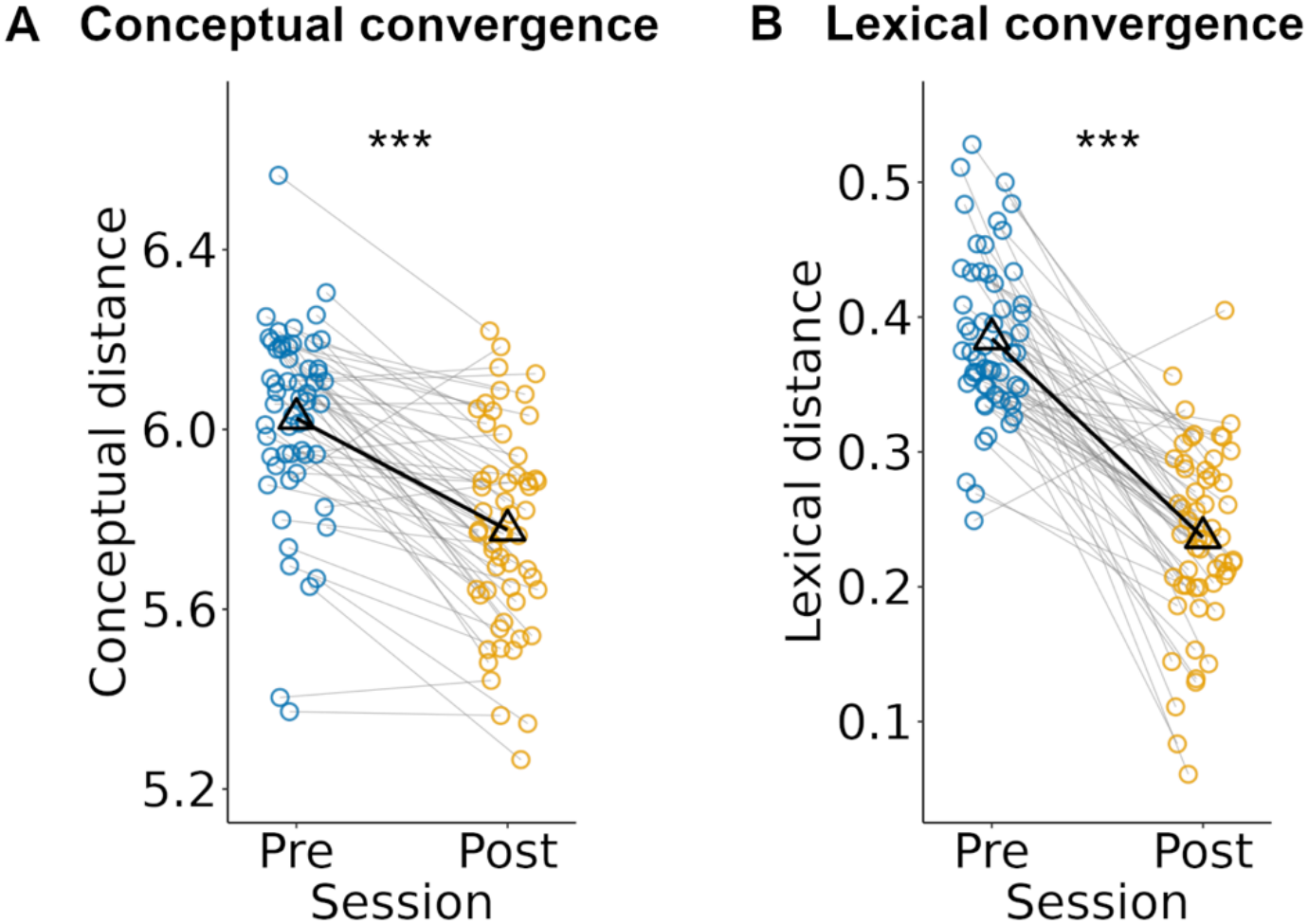
Participants who interacted with each other (real-pairs) converged on their conceptual and lexical representations of the novel objects. **A)** Real-pairs became more similar in their conceptual representations, as indicated by a decrease in the distance of 29 feature ratings from the pre-dialogue to the post-dialogue session. **B)** Real-pairs also became more similar in their lexical representations. For visualization, both conceptual and lexical distances were averaged across the 16 novel objects, yielding one value per real-pair per session. *** *p* < .001.

### Dialogue-driven compression of conceptual space for referents

Beyond leading to convergence of individual feature ratings, dialogue may reshape how the objects are mentally organized, for instance by changing the number of dimensions needed to represent the objects. For each participant and session, we estimated the dimensionality of the conceptual space as the number of principal components explaining most of the variance in the feature ratings. This measure captures whether interaction led to a compression or expansion of representational space following the referential game (**Figure 1F**) (Ito & Murray, 2023).

Dimensionality fell reliably from pre- to post-dialogue (Wilcoxon signed-rank test: *V* = 1010, *p* = .006), indicating that participants came to represent the objects with fewer, more informative dimensions. This compression is consistent with a shift toward more abstract object representations after interaction (Bernardi et al., 2020; Mack et al., 2020).

### *Ventromedial prefrontal cortex (vmPFC) representations are associated with dialogue-driven* changes in conceptualizations of referents

To examine how dialogue-driven conceptual change is neurally supported, we used inter-subject representational similarity analysis (IS-RSA) (Finn et al., 2020; Nummenmaa et al., 2012), based on linear mixed-effect models (Chen et al., 2017), to relate participants’ conceptual and neural representations of the objects before and after dialogue, while controlling for their lexical representations (**Figure 1G**). This approach allowed us to assess whether dialogue modulated the relationship between conceptual and neural similarity over time while controlling for lexical overlap. As dialogue reduces object-related conceptual distances within real-pairs (**Figure 2A**), we identified brain regions with a corresponding change in how strongly the objects’ conceptual structure was reflected in their neural representations (**Figure 3A**). Across participants, the coupling between conceptual and neural similarity changed with dialogue in the right ventromedial prefrontal cortex (vmPFC): participants with more similar concepts had more similar vmPFC responses before dialogue, but this coupling was no longer detectable afterward. Linear mixed-effects modeling confirmed a significant negative interaction between conceptual similarity and session on neural similarity in the right vmPFC (*t*(6211) = −4.33, *p*_FWE_ = .003; **Figure 3B**), after family-wise error correction across parcels and after accounting for lexical similarity. Thus, vmPFC activity distinguished individual conceptualizations of the objects before the game but not after—consistent with dialogue-driven convergence and compression reducing the between-participant variability that vmPFC activity had earlier differentiated.

**Figure 3.**
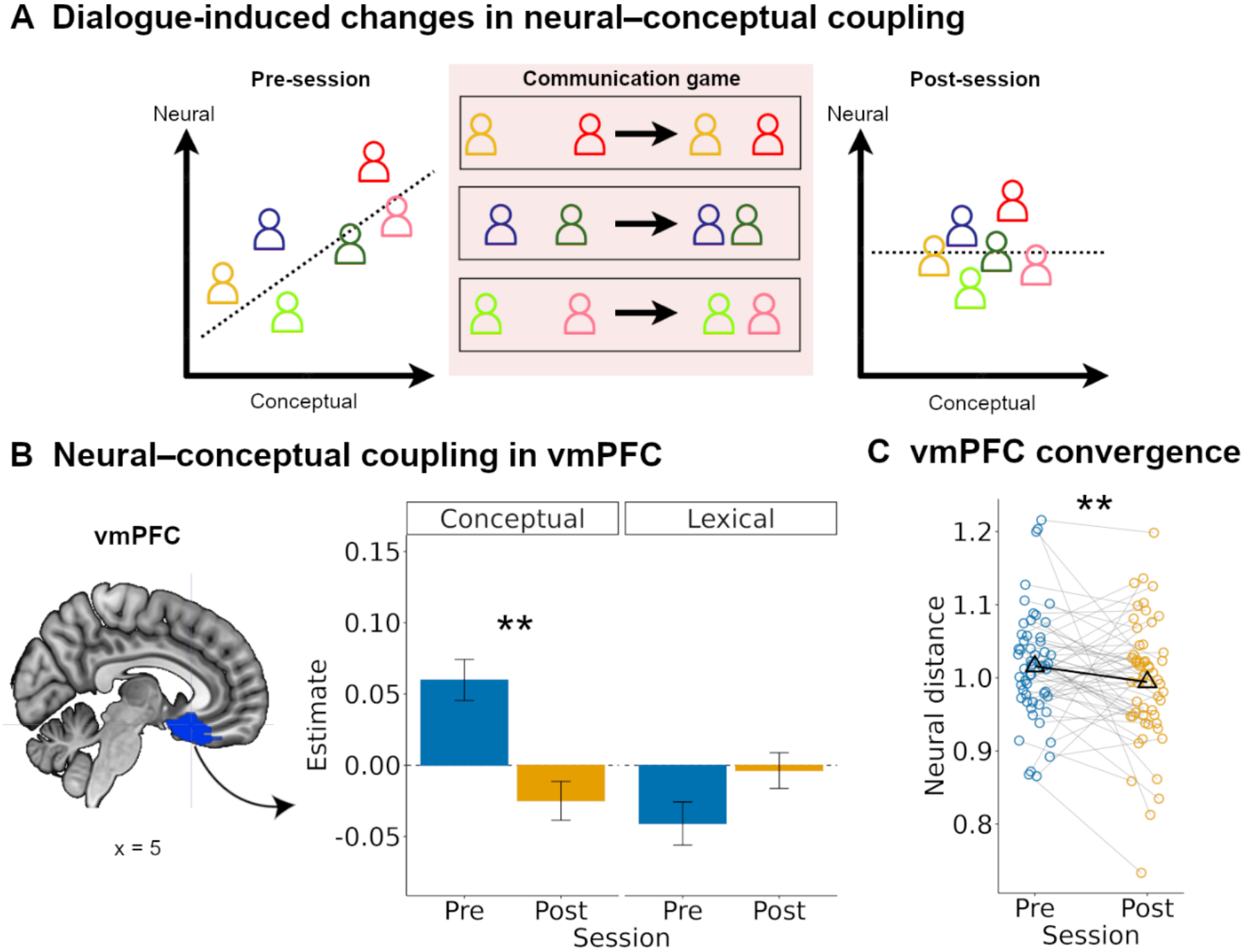
Dialogue changes the coupling between conceptual and neural representations of the objects, localized to the right vmPFC. **A)** Using IS-RSA, we tested whether dialogue altered the association between participants’ conceptual and neural similarity, while controlling for lexical overlap. Because dialogue reduces conceptual distances between partners (Figure 2), we searched for regions in which the correspondence between conceptual and neural similarity changed correspondingly from pre- to post-dialogue. **B)** IS-RSA revealed a significant interaction effect between conceptual representations and session (pre/post) on neural similarity in the right vmPFC (*p*_FWE_ = .003). The association between conceptual and neural representations was present before the dialogue but no longer detectable after it. This effect held after controlling for lexical similarity (lexical estimates shown for comparison). **C)** A pair-level analysis showed that real-pairs became more similar in their vmPFC representations of the objects after dialogue. For visualization, neural distances were averaged across the 16 novel objects, yielding one value per real-pair per session. ** *p* < .01.

### vmPFC representations of referents become more similar within real-pairs after dialogue

If dialogue aligns conceptual representations across interlocutors, interacting partners should not only vary less as a group but also become more neurally similar to each other within real pairs. We tested this prediction about pair-level neural convergence within the vmPFC region identified above. Linear mixed-effects modeling showed increased vmPFC similarity in object-related responses after the dialogue (main effect of session: *t*(1720) = −2.66, *p* = .008), and permutation testing showed that this increase was greater for real pairs than for pseudo-pairs (*p* = .04; **Figure 3C**). Together with the IS-RSA result, these findings indicate a dialogue-specific alignment of vmPFC representations within interacting pairs, consistent with convergence on shared, compressed conceptual representations of the referents following communication.

### Control and exploratory analyses

Control analyses confirmed the robustness of the vmPFC convergence effect (**SI Results**). Exploratory analyses identified two further regions - the left parahippocampal gyrus and, more weakly, the right postcentral gyrus – where the coupling between conceptual and neural representations was absent before dialogue but emerged after it (**Supplementary Table 3**). Unlike the vmPFC effect, neither showed real-pair specificity (**SI Results; Supplementary Figure 4**). If confirmed, these exploratory findings raise the possibility that the parahippocampal gyrus supports retrieval of episodic memories formed during the dialogue, with the postcentral effect possibly indexing the manual and facial gestures bound to those episodes. On this reading, this post-dialogue neural effect does not relate to the observed compression of the conceptual geometry of the referents, but rather to similarities in the encoding history. The emergence of pair-specific low-dimensional conceptual axes seen in vmPFC might be complemented with a generic episodic retrieval in memory and sensory systems.

## Discussion

In dialogue, communicators suggest and attribute meaning by using context-dependent inferential processes (Clark, 1996; Dor, 2015; Levinson, 2024). Unlike engineered devices, built around fixed signal–referent mappings, human communicators need to continually coordinate meaning against referential flexibility and contextual dependency. They might do so by extracting a compressed shared structure from their common experience, while filtering out communicatively irrelevant content.

We found that communicative coordination leaves measurable traces in both conceptual and neural representational spaces of the interlocutors. After a face-to-face referential game, pairs of interlocutors became more similar in how they conceptualized the objects they had discussed. This interpersonal convergence was accompanied by a reduction in the dimensionality of individual conceptual spaces, a compression toward more abstract representations (Rigotti et al., 2013). These conceptual changes had a neural counterpart in the vmPFC. Across participants, the coupling between conceptual and neural similarity weakened after dialogue, and interacting partners’ vmPFC representations became more similar to each other. These findings point to a mechanism for conceptual coordination between interlocutors. The vmPFC supports the learning of abstract relations by down-weighting inconsequential stimulus features (Costa et al., 2021; Mack et al., 2020) and by reducing representational dimensionality (Schuck et al., 2016). Our findings suggest that the same cognitive operation supports referential coordination, tracked here pair-by-pair as dialogue reduces the conceptual distance between interlocutors.

### From lexical alignment to conceptual coordination

A large literature has related brain responses to lexical statistics or experiential features, treating semantic content as a stationary property of words and linking lexical/feature distances to neural distances in distributed temporal–parietal–frontal networks (Fernandino et al., 2022; Frisby et al., 2023; Hoffman et al., 2018; Martin, 2016; Ralph et al., 2017). Yet these correspondences weaken once context is introduced (Deniz et al., 2023), exposing the limits of lexical accounts for explaining how referents are coordinated in interaction. Our design targeted that gap by quantifying, within each individual, the conceptual structure of the very objects used in dialogue, and by contrasting real and pseudo-pairs to isolate interpersonal coordination. We observed that pairs of interlocutors converged in both concepts and lexical labels, as well as in neural representations after controlling for lexical similarity. The findings indicate that interlocutors’ referential coordination operates beyond the words they exchange in a dialogue.

### vmPFC as a hub for concept space compression during social coordination

The vmPFC has been characterized as representing knowledge in low-dimensional map-like state formats that support generalization (Behrens et al., 2018; Bernardi et al., 2020; Schuck et al., 2016), and as compressing task-relevant structure during concept learning (Mack et al., 2020). The present vmPFC findings fit this role: the pre-dialogue coupling between conceptual and neural similarity weakened post-dialogue, while interlocutors’ vmPFC representations grew more alike—as expected if dialogue reduces the dimensionality of the referents’ representations and yields a more homogeneous neural landscape across individuals. Such compression can bring idiosyncratic pre-dialogue conceptualizations into a shared—and therefore neurally more similar—space fitted to the task’s boundary conditions.

### Interpretational issues, specificity, and limitations

Several design features support the specificity of the findings. Novel objects minimized reliance on pre-existing lexical conventions and promoted pair-specific negotiation; within-participant measures of conceptual and lexical structure before and after the dialogue let us track representational reorganization; the real- versus pseudo-pair contrast controlled for time, familiarity, and generic task exposure; and the IS-RSA mixed-effects framework separated conceptual from lexical contributions to neural similarity, directly targeting inter-subject neural convergence. Because representational convergence was absent or weaker in pseudo-pairs, it reflects the dialogue itself rather than test–retest effects. And because dialogue measurably reduced the conceptual distance between partners, we could test the neural counterpart of that convergence directly—after removing the contribution of shared lexical choices—localizing it to the right vmPFC.

Two constraints bound these conclusions. First, the objects and the task were deliberately tailored to amplify the referential flexibility and context-dependence present in all communication. It remains to be seen whether comparable conceptual compression of the referents and vmPFC convergence arise in more spontaneous dialogue. Second, we identified referent-related neural responses with a one-back task administered before and after the interaction, not during it. Capturing the moment-to-moment dynamics that produce the observed reorganization—beyond stimulus-driven inter-brain synchronization and short-term prediction—will require simultaneous recording from both interacting brains during dialogue (Koike et al., 2025; Speer et al., 2026; Wang et al., 2024).

### Implications for theories of meaning in the brain

These observations bridge interactive accounts of communication and neural theories of conceptual representation. The finding that interlocutors’ concept spaces compress and align—accompanied by vmPFC convergence—argues for a flexible, context-dependent semantic system that actively reconfigures during social coordination, rather than a static mapping from words to meanings. On this view, the vmPFC selects low-dimensional, task-relevant conceptual axes that make referential choices easier and more predictable for both partners. The same principle helps explain why lexical-only models struggle with sentences and discourse: when coordination demands rise, interlocutors reshape the conceptual landscape itself.

## Materials and methods

### Participants

A total of 142 right-handed, native Dutch speakers (71 pairs) participated in the study. After exclusions, analyses were conducted on 112 participants forming 56 interaction pairs (28 mixed-sex, 23 all-female, and 5 all-male pairs; mean age = 22.7 years, range = 18–33). Details of exclusion criteria are provided in the **SI Methods**.

### Procedure, stimuli, and behavioral tasks

Participants completed all tasks in a single laboratory visit. After providing informed consent, unacquainted participants individually completed a pre-dialogue session (Features task, Naming task, one-back fMRI task), followed by a face-to-face referential communication game. A post-dialogue session then followed, consisting of a second one-back fMRI task, and the Features and Naming tasks. The visit concluded with a questionnaire and debriefing. The visit took about 6 to 7 hours in total, including breaks.

Stimuli comprised 16 images of novel objects (“Fribbles”; **Figure 1A**), adapted from Barry et al. (2014). The Fribbles were blue, composite geometric figures sharing a common core with varying appendages and were selected based on pilot testing to elicit diverse conceptualizations across individuals.

Participants individually completed two interspersed behavioral tasks—the Naming task and the Features task, probing lexical and conceptual representations, respectively—in sound-attenuated cubicles. In the Naming task (**Figure 1D**), all Fribbles were displayed simultaneously with randomized positions, and participants named a highlighted target Fribble using one to three words. In the Features task (**Figure 1C**), participants rated each Fribble on 29 semantic and perceptual features using visual analog scales (0–100) (Binder et al., 2016; Eijk et al., 2022). Tasks were administered before and after dialogue with independent randomization of stimulus order.

### Face-to-face dialogue: Referential communication game

Participants completed a face-to-face referential communication task in a sound-attenuated booth. Viewing the same set of 16 Fribbles arranged on their screens—half in matching and half in mismatching positions—one participant (the director) communicated the identity of a highlighted target Fribble to the other (the matcher). After identification, participants judged whether the target occupied the same position on both screens. Roles alternated across trials, and the task was repeated across six rounds, each consisting of 16 trials covering all Fribbles, lasting approximately one hour.

### Behavioral representational dissimilarity matrices

Behavioral data from the Features and Naming tasks were used to construct representational dissimilarity matrices (RDMs) indexing pairwise distances between semantic representations of the stimuli. For each participant and session, we derived conceptual RDMs from the Features task and lexical RDMs from the Naming task. These RDMs served as input for the IS-RSA linking conceptual, lexical, and neural representations, as well as for conceptual and lexical convergence analyses comparing real pairs and pseudo-pairs.

Conceptual RDMs were computed from participants’ feature ratings by calculating Mahalanobis distances between vectors of 29 feature values for each pair of Fribbles. Lexical RDMs were computed from participants’ object names after text standardization and preprocessing; semantic representations of names were obtained using word2vec-based vectors derived from a Dutch corpus (Zeman et al., 2017), and cosine distance was used to quantify dissimilarity between names (Mikolov et al., 2013). Full RDMs spanning participants and sessions were constructed and subsequently subset for the relevant analyses.

### Convergence analyses for conceptual and lexical representations

Behavioral convergence analyses tested whether real-pairs became more similar in their conceptual (Features-based) and lexical (Naming-based) representations of the Fribbles compared to pseudo-pairs. First, we assessed whether representational distances within real pairs decreased from pre- to post-dialogue using linear mixed-effects models. Second, we compared the magnitude of convergence between real and pseudo-pairs using non-parametric permutation testing (10,000 permutations; **Figure 1E**). Conceptual and lexical convergence were analyzed separately, with significance assessed at α = 0.05. Details on the analysis are given in the **SI Methods**.

### Dimensionality analysis of conceptual representations

Dimensionality of feature-based conceptual representations was estimated per participant and session using principal component analysis, defined as the number of components explaining at least 80% of variance (Jazayeri & Ostojic, 2021). Pre- and post-dialogue dimensionality estimates were compared using a paired Wilcoxon test (α = 0.05).

### fMRI acquisition and analysis

During fMRI scanning, participants performed a one-back task with the Fribbles during both the pre- and post-dialogue sessions. Each Fribble was presented 12 times. Functional and anatomical magnetic resonance imaging data were acquired on two 3T Siemens Prisma scanners. fMRI data were preprocessed using SPM12, including motion correction, co-registration, segmentation, spatial normalization to Montreal Neurological Institute space using DARTEL, and spatial smoothing. Neural responses to each Fribble were estimated using first-level general linear models with stimulus-specific regressors and standard nuisance covariates; resulting beta images were used for IS-RSA and pair-level convergence analyses. Task structure and timing, as well as fMRI acquisition parameters, preprocessing, and first-level analyses, are described in detail in the **SI Methods**.

### IS-RSA

We used IS-RSA to test whether dialogue altered the relationship of between-participant neural similarity and conceptual similarity, over and above lexical similarity. Participant-by-participant RDMs were analyzed using linear mixed-effects models (Chen et al., 2017). In each cortical parcel of the Brainnetome atlas (Fan et al., 2016), we tested for interaction effects between session (pre/post) and conceptual similarity on neural similarity while controlling for lexical similarity. Statistical inference included correction for family-wise error across parcels. Full methodological details are provided in the **SI Methods**.

### Neural convergence analysis

Neural convergence analyses tested whether interacting pairs showed increased neural similarity compared to pseudo-pairs, using the same framework as the behavioral convergence analyses. Analyses were restricted to regions identified by IS-RSA as showing dialogue-related decreases in neural–conceptual coupling. Full methodological details are provided in the **SI Methods**.

### Code and data availability

The dataset is stored in the Radboud Data Repository. Because the dataset contains identifiable audio and video recordings, it is not publicly available and can be accessed only after signing a Data Use Agreement. Detailed information on data access procedures is provided in Eijk et al. (2022). All code used to perform the statistical analyses is available on GitHub (https://github.com/simonleipold/fribbles_fMRI).

## Acknowledgements

This work was supported by the Dutch Research Council (NWO; Gravitation Grant 024.001.006 to the Language in Interaction Consortium), by the Swiss National Science Foundation (SNSF; Grants 206557 and 222073 to Simon Leipold), and the European Research Council (ERC; Advanced Grant 101054559 to Ivan Toni).

## References

Anderson, A. J., Binder, J. R., Fernandino, L., Humphries, C. J., Conant, L. L., Raizada, R. D. S., Lin, F., & Lalor, E. C. (2019). An Integrated Neural Decoder of Linguistic and Experiential Meaning. Journal of Neuroscience, 39(45), 8969–8987. 10.1523/JNEUROSCI.2575-18.2019

Barry, T., Griffith, J., De Rossi, S., & Hermans, D. (2014). Meet the Fribbles: Novel stimuli for use within behavioural research. Frontiers in Psychology, 5. https://www.frontiersin.org/article/10.3389/fpsyg.2014.00103

Behrens, T. E. J., Muller, T. H., Whittington, J. C. R., Mark, S., Baram, A. B., Stachenfeld, K. L., & Kurth-Nelson, Z. (2018). What Is a Cognitive Map? Organizing Knowledge for Flexible Behavior. Neuron, 100(2), 490–509. 10.1016/j.neuron.2018.10.002

Bernardi, S., Benna, M. K., Rigotti, M., Munuera, J., Fusi, S., & Salzman, C. D. (2020). The Geometry of Abstraction in the Hippocampus and Prefrontal Cortex. Cell, 183(4), 954–967.e21. 10.1016/j.cell.2020.09.031

Binder, J. R., Conant, L. L., Humphries, C. J., Fernandino, L., Simons, S. B., Aguilar, M., & Desai, R. H. (2016). Toward a brain-based componential semantic representation. Cognitive Neuropsychology, 33(3–4), 130–174. 10.1080/02643294.2016.1147426

Brennan, S. E., & Clark, H. H. (1996). Conceptual pacts and lexical choice in conversation. *Journal of Experimental Psychology: Learning*, Memory, and Cognition, 22(6), 1482–1493. 10.1037/0278-7393.22.6.1482

Casasanto, D., & Lupyan, G. (2015). All Concepts Are Ad Hoc Concepts. In E. Margolis & S. Laurence (Eds.), The Conceptual Mind (pp. 543–566). The MIT Press. 10.7551/mitpress/9383.003.0031

Chang, L., Sam, Jolly, E., Cheong, J. H., Burnashev, A., Chen, A., Clark, M., Frey, S., & Fitzpatrick, P. (2022). *cosanlab/nltools: 0.4.7* [Computer software]. Zenodo. 10.5281/zenodo.7015135

Chen, G., Taylor, P. A., Shin, Y.-W., Reynolds, R. C., & Cox, R. W. (2017). Untangling the relatedness among correlations, Part II: Inter-subject correlation group analysis through linear mixed-effects modeling. NeuroImage, 147, 825–840. 10.1016/j.neuroimage.2016.08.029

Christiansen, M. H., & Chater, N. (2022). The Language Game: How improvisation created language and changed the world. Random House.

Clark, H. H. (1985). Language use and language users. In G. Lindzey & E. Aronson (Eds.), Handbook of social psychology (3rd ed., pp. 179–231). Harper and Row.

Clark, H. H. (1996). Using Language. Cambridge University Press. 10.1017/CBO9780511620539

Clark, H. H., & Wilkes-Gibbs, D. (1986). Referring as a collaborative process. Cognition, 22(1), 1–39. 10.1016/0010-0277(86)90010-7

Costa, K. M., Sengupta, A., & Schoenbaum, G. (2021). The orbitofrontal cortex is necessary for learning to ignore. Current Biology, 31(12), 2652–2657.e3. 10.1016/j.cub.2021.03.045

Deniz, F., Tseng, C., Wehbe, L., Tour, T. D. la, & Gallant, J. L. (2023). Semantic Representations during Language Comprehension Are Affected by Context. Journal of Neuroscience, 43(17), 3144–3158. 10.1523/JNEUROSCI.2459-21.2023

Desbordes, T., Lakretz, Y., Chanoine, V., Oquab, M., Badier, J.-M., Trébuchon, A., Carron, R., Bénar, C.-G., Dehaene, S., & King, J.-R. (2023). Dimensionality and Ramping: Signatures of Sentence Integration in the Dynamics of Brains and Deep Language Models. Journal of Neuroscience, 43(29), 5350–5364. 10.1523/JNEUROSCI.1163-22.2023

Devereux, B. J., Clarke, A., Marouchos, A., & Tyler, L. K. (2013). Representational Similarity Analysis Reveals Commonalities and Differences in the Semantic Processing of Words and Objects. The Journal of Neuroscience, 33(48), 18906–18916. 10.1523/jneurosci.3809-13.2013

Dor, D. (2015). The instruction of imagination: Language as a social communication technology (pp. xii, 259). Oxford University Press. 10.1093/acprof:oso/9780190256623.001.0001

Eijk, L., Rasenberg, M., Arnese, F., Blokpoel, M., Dingemanse, M., Doeller, C. F., Ernestus, M., Holler, J., Milivojevic, B., Özyürek, A., Pouw, W., van Rooij, I., Schriefers, H., Toni, I., Trujillo, J., & Bögels, S. (2022). The CABB dataset: A multimodal corpus of communicative interactions for behavioural and neural analyses. NeuroImage, 264, 119734. 10.1016/j.neuroimage.2022.119734

Fairhall, S. L., & Caramazza, A. (2013). Brain Regions That Represent Amodal Conceptual Knowledge. The Journal of Neuroscience, 33(25), 10552–10558. 10.1523/jneurosci.0051-13.2013

Fan, L., Li, H., Zhuo, J., Zhang, Y., Wang, J., Chen, L., Yang, Z., Chu, C., Xie, S., Laird, A. R., Fox, P. T., Eickhoff, S. B., Yu, C., & Jiang, T. (2016). The Human Brainnetome Atlas: A New Brain Atlas Based on Connectional Architecture. Cerebral Cortex, 26(8), 3508–3526. 10.1093/cercor/bhw157

Fernandino, L., Binder, J. R., Desai, R. H., Pendl, S. L., Humphries, C., Gross, W. L., Conant, L. L., & Seidenberg, M. S. (2016). Concept Representation Reflects Multimodal Abstraction: A Framework for Embodied Semantics. Cerebral Cortex, 26(5), 2018–2034. 10.1093/cercor/bhv020

Fernandino, L., Tong, J.-Q., Conant, L. L., Humphries, C. J., & Binder, J. R. (2022). Decoding the information structure underlying the neural representation of concepts. Proceedings of the National Academy of Sciences, 119(6), Article 6. 10.1073/pnas.2108091119

Frisby, S. L., Halai, A. D., Cox, C. R., Lambon Ralph, M. A., & Rogers, T. T. (2023). Decoding semantic representations in mind and brain. Trends in Cognitive Sciences. 10.1016/j.tics.2022.12.006

Gärdenfors, P. (2000). Conceptual Spaces: The Geometry of Thought. The MIT Press. 10.7551/mitpress/2076.001.0001

Garrod, S., & Anderson, A. (1987). Saying what you mean in dialogue: A study in conceptual and semantic co-ordination. Cognition, 27(2), 181–218. 10.1016/0010-0277(87)90018-7

Gaskell, M. G. (Ed.). (2007). The Oxford Handbook of Psycholinguistics. Oxford University Press. 0.1093/oxfordhb/9780198568971.001.0001

Hallajian, A. H., Koch, S. B. J., Bašnáková, J., Toni, I., & Stolk, A. (2025). Alignment of Representational Complexity as a Latent Control Parameter in Referential Communication. Proceedings of the Annual Meeting of the Cognitive Science Society, 47(0). https://escholarship.org/uc/item/3bk1x8mw

Hoetjes, M., Krahmer, E., & Swerts, M. (2015). On what happens in gesture when communication is unsuccessful. Speech Communication, 72, 160–175. 10.1016/j.specom.2015.06.004

Hoffman, P., McClelland, J. L., & Lambon Ralph, M. A. (2018). Concepts, control, and context: A connectionist account of normal and disordered semantic cognition. Psychological Review, 125(3), 293–328. 10.1037/rev0000094

Holler, J., & Levinson, S. C. (2019). Multimodal Language Processing in Human Communication. Trends in Cognitive Sciences, 23(8), 639–652. 10.1016/j.tics.2019.05.006

Holler, J., & Wilkin, K. (2011). Co-Speech Gesture Mimicry in the Process of Collaborative Referring During Face-to-Face Dialogue. Journal of Nonverbal Behavior, 35(2), 133–153. 10.1007/s10919-011-0105-6

Huth, A. G., De Heer, W. A., Griffiths, T. L., Theunissen, F. E., & Gallant, J. L. (2016). Natural speech reveals the semantic maps that tile human cerebral cortex. Nature, 532(7600), 453–458. 10.1038/nature17637

Huth, A. G., Nishimoto, S., Vu, A. T., & Gallant, J. L. (2012). A Continuous Semantic Space Describes the Representation of Thousands of Object and Action Categories across the Human Brain. Neuron, 76(6), 1210–1224. 10.1016/j.neuron.2012.10.014

Ito, T., & Murray, J. D. (2023). Multitask representations in the human cortex transform along a sensory-to-motor hierarchy. Nature Neuroscience, 26(2), Article 2. 10.1038/s41593-022-01224-0

Jazayeri, M., & Ostojic, S. (2021). Interpreting neural computations by examining intrinsic and embedding dimensionality of neural activity. *Current Opinion in Neurobiology*, Computational Neuroscience, 70, 113–120. 10.1016/j.conb.2021.08.002

Kauf, C., Tuckute, G., Levy, R., Andreas, J., & Fedorenko, E. (2024). Lexical-Semantic Content, Not Syntactic Structure, Is the Main Contributor to ANN-Brain Similarity of fMRI Responses in the Language Network. Neurobiology of Language, 5(1), 7–42. 10.1162/nol_a_00116

Koike, T., Okazaki, S., Sumiya, M., Nakagawa, E., Hirotani, M., & Sadato, N. (2025). The neural basis of sharing information through goal-directed conversation: A hyperscanning functional magnetic resonance imaging study. Cortex, 187, 74–97. 10.1016/j.cortex.2024.11.026

Lambon Ralph, M. A., Sage, K., Jones, R. W., & Mayberry, E. J. (2010). Coherent concepts are computed in the anterior temporal lobes. Proceedings of the National Academy of Sciences, 107(6), 2717–2722. 10.1073/pnas.0907307107

Levinson, S. C. (2006). On the Human “Interaction Engine.” In S. C. Levinson & N. J. Enfield (Eds.), Roots of Human Sociality (1st ed., pp. 39–69). Routledge.

Levinson, S. C. (2024). The Dark Matter of Pragmatics: Known Unknowns. Elements in Pragmatics. 10.1017/9781009489584

Lüdecke, D., Ben-Shachar, M. S., Patil, I., Waggoner, P., & Makowski, D. (2021). performance: An R Package for Assessment, Comparison and Testing of Statistical Models. Journal of Open Source Software, 6(60), 3139. 10.21105/joss.03139

Mack, M. L., Preston, A. R., & Love, B. C. (2020). Ventromedial prefrontal cortex compression during concept learning. Nature Communications, 11(1), Article 1. 10.1038/s41467-019-13930-8

Mandera, P., Keuleers, E., & Brysbaert, M. (2017). Explaining human performance in psycholinguistic tasks with models of semantic similarity based on prediction and counting: A review and empirical validation. *Journal of Memory and Language*, 92, 57–78. 10.1016/j.jml.2016.04.001

Marti, L., Wu, S., Piantadosi, S. T., & Kidd, C. (2023). Latent Diversity in Human Concepts. Open Mind, 7, 79–92. 10.1162/opmi_a_00072

Martin, A. (2016). GRAPES—Grounding representations in action, perception, and emotion systems: How object properties and categories are represented in the human brain. Psychonomic Bulletin & Review, 23(4), 979–990. 10.3758/s13423-015-0842-3

Mikolov, T., Chen, K., Corrado, G., & Dean, J. (2013). *Efficient Estimation of Word Representations in Vector Space* (arXiv:1301.3781). arXiv. 10.48550/arXiv.1301.3781

Mikolov, T., Sutskever, I., Chen, K., Corrado, G. S., & Dean, J. (2013). Distributed Representations of Words and Phrases and their Compositionality. Advances in Neural Information Processing Systems, 26. https://proceedings.neurips.cc/paper/2013/hash/9aa42b31882ec039965f3c4923ce901b-Abstract.html

Pereira, F., Lou, B., Pritchett, B., Ritter, S., Gershman, S. J., Kanwisher, N., Botvinick, M., & Fedorenko, E. (2018). Toward a universal decoder of linguistic meaning from brain activation. Nature Communications, 9(1), 963. 10.1038/s41467-018-03068-4

Pickering, M. J., & Garrod, S. (2004). Toward a mechanistic psychology of dialogue. Behavioral and Brain Sciences, 27(2), 169–190. 10.1017/S0140525X04000056

Poncelet-Romaneli, M., Glasman, T., Hallajian, A. H., Bašnáková, J., Galantucci, B., & Toni, I. (2025). Fine-tuning conceptual structure of referents through coordinated interaction. Proceedings of the Annual Meeting of the Cognitive Science Society, 47.

Ralph, M. A. L., Jefferies, E., Patterson, K., & Rogers, T. T. (2017). The neural and computational bases of semantic cognition. Nature Reviews Neuroscience, 18(1), Article 1. 10.1038/nrn.2016.150

Reddy, M. J. (1993). The conduit metaphor: A case of frame conflict in our language about language. In A. Ortony (Ed.), Metaphor and Thought (2nd ed., pp. 164–201). Cambridge University Press. 10.1017/CBO9781139173865.012

Rigotti, M., Barak, O., Warden, M. R., Wang, X.-J., Daw, N. D., Miller, E. K., & Fusi, S. (2013). The importance of mixed selectivity in complex cognitive tasks. Nature, 497(7451), Article 7451. 10.1038/nature12160

Schuck, N. W., Cai, M. B., Wilson, R. C., & Niv, Y. (2016). Human Orbitofrontal Cortex Represents a Cognitive Map of State Space. Neuron, 91(6), 1402–1412. 10.1016/j.neuron.2016.08.019

Shannon, C. E. (1948). A mathematical theory of communication. The Bell System Technical Journal, 27(3), 379–423. The Bell System Technical Journal. 10.1002/j.1538-7305.1948.tb01338.x

Speer, S. P. H., Sened, H., Mwilambwe-Tshilobo, L., Tsoi, L., Burns, S. M., Falk, E. B., & Tamir, D. I. (2026). Finding agreement: Functional magnetic resonance imaging hyperscanning reveals that mental state space exploration facilitates opinion alignment. Journal of Personality and Social Psychology, 131(1), 22–44. 10.1037/pspa0000484

Sperber, D., & Wilson, D. (1995). Relevance: Communication and cognition (2nd ed., pp. viii, 326). Blackwell Publishing.

Stephens, G. J., Silbert, L. J., & Hasson, U. (2010). Speaker-listener neural coupling underlies successful communication. Proceedings of the National Academy of Sciences, 107(32), 14425–14430. 10.1073/pnas.1008662107

Stolk, A., Bašnáková, J., & Toni, I. (2022). Joint epistemic engineering: The neglected process in human communication. In A. M. García & A. Ibáñez (Eds.), The Routledge Handbook of Semiosis and the Brain (1st ed.). Routledge. https://osf.io/rwfe6

Stolk, A., Verhagen, L., & Toni, I. (2016). Conceptual Alignment: How Brains Achieve Mutual Understanding. Trends in Cognitive Sciences, 20(3), Article 3. 10.1016/j.tics.2015.11.007

Wang, X., Lu, K., He, Y., Qiao, X., Gao, Z., Zhang, Y., & Hao, N. (2024). Dynamic brain networks in spontaneous gestural communication. Npj Science of Learning, 9(1), 59. 10.1038/s41539-024-00274-2

Zeman, D., Popel, M., Straka, M., Hajič, J., Nivre, J., Ginter, F., Luotolahti, J., Pyysalo, S., Petrov, S., Potthast, M., Tyers, F., Badmaeva, E., Gokirmak, M., Nedoluzhko, A., Cinková, S., Hajičjr., J., Hlaváčová, J., Kettnerová, V., Urešová, Z., … Li, J. (2017). CoNLL 2017 Shared Task: Multilingual Parsing from Raw Text to Universal Dependencies. In J. Hajič & D. Zeman (Eds.), Proceedings of the CoNLL 2017 Shared Task: Multilingual Parsing from Raw Text to Universal Dependencies (pp. 1–19). Association for Computational Linguistics. 10.18653/v1/K17-3001

