## Supplemental Information for "Neural implementation of conceptual convergence in face-to-face dialogue"

[$] equal first authors; [#] equal last authors

### SI Methods

#### *Participants*

In total, 142 right-handed, native Dutch speaking participants (71 pairs) participated in the study. Of these, eleven individuals were excluded from the data analysis: Five were excluded due to scanner breakdown, two for not following instructions, one due to experimenter error, one due to software malfunction, one because of exceeding our age criterion (18–40 years old), and one due to pressing the panic button in the magnetic resonance imaging (MRI) scanner before the collection of the T1-weighted anatomical image. An additional seven participants were excluded from further analysis (but included in generating the MRI template, see below): three due to a missing fMRI run, two because of excessive movement during fMRI scanning, one because of poor behavioral performance in the one-back fMRI task, and one due to a substantial shift in position between the first four fMRI runs and the last one. The twelve interaction partners of the removed participants were also excluded. The remaining 112 participants, organized into 56 interaction pairs (28 mixed-sex pairs, 23 all-female pairs, and 5 all-male pairs; mean age 22.7 years old, age range 18–33 years), were used in the analyses presented here. For our main analysis of assessing convergence in conceptual and neural representations (i.e. a decrease in distance of these representations) within the 56 interaction pairs, we had 80% statistical power to detect effects of at least small to medium effect size (Cohen’s $d > 0.35$).

#### *Procedure*

Participants performed several tasks, with breaks in between, during a single visit to the Donders Centre for Cognitive Neuroimaging in Nijmegen, the Netherlands (Eijk et al., 2022). Here, we provide an overview of the procedure (**Figure 1B**), followed by a detailed description of each task below: Participants were brought into the laboratory in pairs but had signed up separately and did not know each other beforehand. Each pair was asked not to talk to each other before the interaction part of the study, and not to talk about the tasks during the breaks. After the participants were given an overview of the procedures and provided their informed consent, each participant individually performed a series of tasks (hereafter referred to as the *pre-dialogue session*): the *Naming task*, the *Features task*, a one-back fMRI task, and a phonological test (not discussed here). A pair-based communication game followed, with live face-to-face multimodal interaction, in which participants performed interleaved referential communication and localization games. This was followed by another series of individual tasks (the *post-dialogue session*), namely, a second one-back fMRI task, Naming task, Features task, and a movie-watching fMRI task (not discussed here). Participants from each pair were scanned approximately at the same time in each scanning session. After answering a written questionnaire, each participant was debriefed before leaving the lab.

#### *Stimuli*

The current study used 16 images of novel objects as stimuli, which were composite geometric figures known as Fribbles (**Figure 1A**), adapted from Barry et al. (2014). These objects were colored blue and shown on a light gray background. Our adaptations from the original stimuli were guided by pilot tests aimed at ensuring that each Fribble would evoke different conceptualizations across individuals. The Fribbles used in the tasks consisted of different appendices on the same core element (a cup-like shape).

#### *Behavioral tasks*

Two different behavioral tasks, the Naming task and the Features task, were performed individually by each participant in dedicated sound-proof cubicles while sitting in front of a 24-

inch screen (BENQ 24" Full HD [1920 x 1080] x 120 Hz LED TFT), and delivering their responses with a keyboard and a mouse. For each Fribble, participants performed the Naming task and then the Features task, in that order, before moving on to the next Fribble.

In the Naming task (**Figure 1D**), the 16 Fribbles were presented together across the screen, their position randomized across participants. On each trial, participants were asked to name the Fribble framed in a red square, using one to three words of their choice, which would allow the other member of the pair to find that Fribble among the others displayed on the screen. The order of the Fribbles on the screen, as well as the order in which the to-be-named Fribbles were presented, was randomized across participants.

In the Features task (**Figure 1C**), each Fribble was presented in the left top corner of the screen, next to the statement “To what extent do you view this picture as …”. Participants were asked to use a linear visual analog scale to report, in their own view, how well each Fribble matched 29 different features, based on Binder et al. (2016) (e.g., pointy, symmetrical, human, related to movement; full list in **Supplementary Table 1**). The left end of the scale (0) represented no match (or: not applicable), and the right end of the scale (100) represented a very strong match between the Fribble on the screen and the feature indicated on the scale. For each feature, participants were asked to report their judgment by moving a red cursor (initially placed in the middle of the scale) on a white scale using the mouse. They were asked to take a few seconds per feature. Only after participants had moved the cursor for each of the 29 features, they could move to the next trial.

The Naming and Features tasks and instructions in the post-dialogue session were similar to those in the pre-dialogue session but with a different individual random order of Fribble presentations per participant. In the Naming task of the post-dialogue session, participants were additionally instructed that they were allowed to give the same name as in the pre-dialogue session, but they did not have to.

**Supplementary Table 1.** Prompts used in the *Features task*. The 29 features that participants saw on the screen in the Features task in original Dutch with English translations. A lead-in sentence was displayed at the top of the screen (“In hoeverre zie je dit plaatje als …”; English translation: “To what extent do you view this picture as …”).

| Number | Feature (original Dutch) | Feature (English translation) |
| --- | --- | --- |
| 1 | afgerond | rounded |
| 2 | puntig | pointy |
| 3 | symmetrisch | symmetrical |
| 4 | langwerpig | elongated |
| 5 | plat | flat |
| 6 | compact | compact |
| 7 | visueel complex | visually complex |
| 8 | aandacht vragend | demanding attention |
| 9 | iets met een kenmerkende kleur | something with a characteristic color |
| 10 | licht of helder om te zien | light or bright on the eyes |
| 11 | groot | large |
| 12 | klein | small |
| 13 | iets met een kenmerkende smaak | something with a characteristic taste |
| 14 | iets met een kenmerkende geur | something with a characteristic smell |
| 15 | makkelijk hoorbaar | easily hearable |

| | | |
|---|---|---|
| 16 | gerelateerd aan beweging | related to movement |
| 17 | menselijk | human |
| 18 | iets met een hoofd/gezicht | something with a head/face |
| 19 | iets met een lichaam | something with a body |
| 20 | gerelateerd aan acties met het gezicht/de mond | related to actions with the face/the mouth |
| 21 | gerelateerd aan acties met de hand/arm | related to actions with the hand/arm |
| 22 | gerelateerd aan acties met de voet | related to actions with the foot |
| 23 | iets met een vaste plaats/locatie | something with a fixed place/location |
| 24 | iets waarvoor tijd (tijdstip of duur) relevant is | something for which time (point in time or duration) is relevant |
| 25 | iets waar jij directe ervaring mee hebt | something you have direct experience with |
| 26 | iets wat jou of anderen helpt | something that helps you or others |
| 27 | iets waardoor je verrast wordt | something that you are surprised by |
| 28 | positief/plezierig | positive/pleasant |
| 29 | negatief/onplezierig | negative/unpleasant |

##### *Face-to-face dialogue: Referential communication game*

Participants were provided with written instructions for the interactive game, followed by a verbal summary, and had the opportunity to ask questions. The interaction took place in a large, sound-attenuated booth. Participants stood upright, facing each other with a table between them and two computer monitors directed towards them, slightly tilted upwards (**Figure 1B**). During both games, participants were free to communicate in any manner they chose. They were simply requested to maintain their approximate positions behind their screens, marked by a white cross on the floor.

Throughout the games, participants simultaneously viewed all 16 Fribbles displayed on their screens in a different arrangement scattered across the screen. While the positions of the 16 Fribbles was consistent on both screens, the specific Fribble at each position varied between participants for half of the Fribbles, and was identical for the remaining half. In each trial, participants engaged in two games. In the first game, a referential communication game, one participant (the director) saw a red square highlighting one of the Fribbles on their screen. The director's task was to communicate to the other participant (the matcher), which of the Fribbles was highlighted by a red square, enabling the matcher to identify the same Fribble on their own screen. Upon identification of the Fribble, the matcher was required to say out loud the label (letter or a number) adjacent to the selected Fribble on their screen and then press a button to proceed. The second game was a localization game, in which participants were required to determine whether the highlighted Fribble occupied the same or a different position on their respective screens. The matcher had to press a yellow button if the positions matched and a red button if they differed. Subsequently, the next trial started with a red square surrounding a different Fribble, accompanied by a switch in the director and matcher roles. Each Fribble was discussed once per round, after which the configuration of Fribbles on both screens was altered. The participants engaged in six consecutive rounds of the games. The sequence of the Fribbles was randomized for each round but remained consistent across all pairs. The entire interaction lasted approximately one hour on average.

##### *Statistical analysis of behavioral task data*

Behavioral data from the Naming and Features tasks were used to construct representational dissimilarity matrices (RDMs) for each participant and each task, yielding lexical and conceptual RDMs, respectively. Each RDM quantified pairwise dissimilarities between the semantic representations of the stimuli. These RDMs were used in two complementary analyses. First, they were used in the behavioral convergence analysis to test whether participants who interacted (real-pairs) became more similar in their representations of the stimuli than matched pseudo-pairs who did not interact with each other. Second, they were used in an inter-subject representational similarity analysis (IS-RSA) to relate semantic and neural representations across participants.

##### Naming task – lexical RDMs

In the Naming task, participants were asked to name each Fribble using a maximum of three words. All responses underwent a standardized preprocessing procedure that included removal of specific characters (indicated here between <>: <‘>, <“>, <()>, <&>, <+>, <.>, <;>), replacement of the characters <-> and </> with spaces, conversion of <=> to the word *is*, correction of unambiguous spelling errors, conversion to lowercase, and transformation of numerals into their word equivalents.

The processed words were then matched against the corpus used for word2vec analysis (Mikolov, Chen, et al., 2013; Mikolov, Sutskever, et al., 2013) using SNAUT (Mandera et al., 2017) (**Figure 1D**). Words not present in the corpus were corrected where possible, and unlisted compound words were split into their constituent parts. This procedure yielded 3,582 names with valid corpus entries, while two names contained words without corresponding corpus representations and were treated as missing data. For multi-word names, word vectors were summed to obtain a single lexical representation per name.

Pairwise cosine distances between all name representations were then computed using SNAUT, resulting in a Naming RDM of size 3584 × 3584 (16 Fribbles × 2 sessions × 112 participants). This full matrix was subsequently used to extract the participant- and session-specific RDMs required for the subsequent analyses. Lexical distances were derived from word co-occurrence statistics based on the Dutch NLPL CoNLL17 corpus (Zeman et al., 2017), which was selected because it is a Dutch-language corpus containing interactional data.

##### Features task – conceptual RDMs

In the Features task, participants rated the extent to which each Fribble matched 29 features using linear visual analog scales. The position of the cursor on each scale was converted into a centesimal score, yielding a vector of 29 feature values for each Fribble, participant, and session (pre/post) (**Figure 1C**). Pairwise dissimilarities between feature vectors were computed using the Mahalanobis distance. Distances were calculated within and across participants and sessions, resulting in a Features RDM of size 3584 × 3584 (16 Fribbles × 2 sessions × 112 participants). This full matrix was subsequently used to extract the participant- and session-specific RDMs required for the downstream analyses.

##### Convergence analyses for conceptual and lexical representations

Behavioral convergence analyses tested whether interaction between pairs of participants (real-pairs) led to increased similarity (i.e., reduced representational distance) in conceptual (Features task) and lexical (Naming task) representations of the Fribbles, relative to pairs that did not interact with each other (pseudo-pairs). All analyses were conducted separately for conceptual and lexical representations.

For each real-pair $k$, consisting of participants $i$ and $j$ (56 pairs in total), we extracted a pair-specific, asymmetric 16 × 16 stimulus-by-stimulus RDM from the full Features and Naming RDMs. In these matrices, columns corresponded to participant $i$’s representations of the Fribbles and rows to participant $j$’s representations. To ensure that only representations of identical stimuli were compared across participants, all off-diagonal elements (i.e., distances between different Fribbles) were discarded and only the diagonal was retained. This diagonal was then vectorized, yielding a 16-element distance vector per pair and session (**Figure 1E**), reflecting distances between corresponding stimuli (e.g., participant $i$'s and participant $j$'s representation of Fribble #2).

##### *Linear mixed-effects models*

First, to test whether real-pairs exhibited a robust reduction in representational distance following interaction, the stimulus-level distance vectors were analyzed using linear mixed-effects models implemented in *R* (RRID:SCR_001905; version 4.3.3), with model estimation performed using the *lme4* package (RRID:SCR_015654; version 1.1-35.3). Separate models were fitted for lexical and conceptual distances. In each model, the dependent variable was the representational distance for real-pair $k$ for each Fribble, with Session (pre/post) entered as a fixed effect. Random intercepts were included for Fribble and for pair to account for the non-independence of the 32 stimulus-specific distance values contributed by each pair across sessions.

##### *Permutation tests*

In a second step, the magnitude of behavioral convergence observed in real-pairs was directly compared with that observed in pseudo-pairs using a non-parametric permutation test (**Figure 1E**). For each real-pair, convergence was quantified as the change in representational distance from pre- to post-interaction by subtracting post-dialogue session distances from pre-dialogue session distances, yielding a 16-element difference vector that captured stimulus-specific changes in representational similarity. An identical procedure was applied to all possible pseudo-pairs to obtain corresponding difference vectors reflecting representational change between participants who had not interacted with each other.

For each real-pair, the 16-element difference vector was first averaged across stimuli, and these pair-level means were then averaged across the 56 real-pairs to derive a single mean convergence score, which served as the test statistic. To generate a null distribution, 56 pairs were repeatedly sampled at random from the combined pool of real and pseudo-pairs, and the mean convergence score was recomputed for each sample. This resampling procedure was repeated 10,000 times, yielding a null distribution under the assumption of no difference in convergence between real and pseudo-pairs. The $p$-value was computed as the proportion of permutations in which the mean convergence score exceeded the observed score for the real-pairs (with a +1 correction to avoid $p$-values of zero), divided by the total number of permutations. For all analyses, statistical significance was assessed at an alpha level of 0.05.

The same analytical framework was applied to the neural convergence analysis, using RDMs from the ventromedial prefrontal cortex (vmPFC) parcel of interest and assessing convergence with both linear mixed-effects models and permutation tests.

#### Dimensionality analysis of conceptual representations

The dimensionality analysis examined whether face-to-face dialogue led to a reduction of the conceptual–representational space across participants, as assessed in the Features task. Conceptual representations were defined in a 29-dimensional feature space corresponding to the features used by participants to rate each of the 16 Fribbles. For each participant and session (pre/post), dimensionality was estimated using principal component analysis (PCA), applied to mean-centered feature ratings and implemented in *Python* (RRID:SCR_008394; version 3.7.13) using *scikit-learn* (RRID:SCR_002577; version 1.0.2). Dimensionality was operationalized as the number of principal components required to explain at least 80% of the cumulative variance (Jazayeri & Ostojic, 2021). To test whether conceptual dimensionality was reduced following interaction, pre- and post-dialogue session dimensionality estimates were compared using a one-sided Wilcoxon signed-rank test in *R*, with statistical significance assessed at $\alpha = 0.05$.

#### *One-back fMRI tasks*

During fMRI data acquisition, participants performed a one-back task with the novel objects (Fribbles) as stimuli in both the pre-dialogue session and the post-dialogue session. Participants were instructed to indicate via button press on every trial whether the currently presented Fribble was identical to or different from the immediately preceding Fribble, including on the first trial of each run. Prior to scanning, participants practiced the one-back task in a testing cubicle until they completed seven consecutive trials without errors, followed by an additional practice round inside the MRI scanner. Practice stimuli consisted of simple geometric shapes rather than Fribbles.

The experimental task started automatically after five scanner pulses at the beginning of the functional scan. Responses were recorded using a button box operated with the index and middle fingers of the right (dominant) hand. Finger-to-response mappings (“same” vs. “different”) were counterbalanced across participants and held constant across sessions within each participant.

Stimuli were presented using an EIKI LC-XL100 projector (resolution 1024 × 768; refresh rate 60 Hz) and displayed on a screen positioned behind the scanner bore, viewed via a mirror mounted on the head coil. Fribbles were presented sequentially, slightly below the center of the screen, subtending a visual angle of approximately 5°. This size allowed clear perception of the stimuli while minimizing the need for large eye movements.

Each scanning session lasted approximately 30 minutes and comprised two runs, separated by a brief pause during which image acquisition and task performance were suspended while participants remained in the scanner. Across each session, approximately 1,500 functional volumes were acquired. Each Fribble was presented 12 times per session (192 trials total), with a stimulus duration of 2 s and inter-stimulus intervals of 3, 4, or 5 s, evenly distributed across Fribbles. To assess task performance, 32 catch trials per session (2 per Fribble) were included, in which the same Fribble was repeated on consecutive trials. Catch trials were pseudo-randomly interleaved and modeled separately in the fMRI analyses. Each run consisted of three blocks, with each block containing two randomized presentations of all Fribbles, interspersed with five to seven catch trials. The order of stimulus presentation was randomized across participants but kept identical across pre- and post-dialogue session scans within each participant. Between blocks, there was a pause during which a brief summary of the task instructions was displayed for 20 s, followed by a 5 s countdown before the onset of the next block.

#### *Imaging data acquisition*

Neuroimaging data were acquired using two 3T MAGNETOM scanners: Prisma and PrismaFit (Siemens AG, Healthcare Sector, Erlangen, Germany), with each member of a pair scanned in one of the two scanners. Blood oxygenation level dependent (BOLD) functional images were acquired using a multi-band 2D-echo planar imaging (EPI) sequence (Human Connectome Project)(Uğurbil et al., 2013) with repetition time (TR) = 1000 ms, echo time (TE) = 34 ms, flip angle = 60º, 2mm isotropic resolution, field of view (FOV) = 208x208x132 mm. A multi-band acceleration factor of 6 was used in the slice direction, and no parallel imaging was applied in-plane. Phase encoding was applied in the anterior-posterior (AP) direction with a partial Fourier coverage of 7/8. About 750 volumes were acquired in each of the four runs with the one-back task. Anatomical images were acquired with a T1-weighted 3D MPRAGE sequence, integrated parallel acquisition technique (iPAT) acceleration factor = 2, with TR = 2200 ms, TE = 2 ms, inversion time (TI) = 1100 ms, flip angle = 11°, 0.8 mm isotropic resolution, FOV = 256x240x166 mm; and with a T2-weighted turbo spin echo (TSE) sequence with variable flip angle, TR = 3200 ms, TE = 569 ms, echo spacing = 4.12 ms, turbo factor = 314, 0.8 mm isotropic resolution, and FOV = 256x240x166 mm.

##### *fMRI – preprocessing*

Preprocessing of imaging data was performed using SPM12 (RRID:SCR_007037; Wellcome Department of Imaging Neuroscience, London, UK). Specifically, the first volume of each run from both pre- and post-dialogue sessions was co-registered to the first volume of the first run of the pre-dialogue session, and all volumes within each run were subsequently realigned to the first volume of that run using a six-parameter rigid-body transformation (three translations and three rotations), with the resulting parameters serving as estimates of head motion. The T2-weighted anatomical image was co-registered to the mean functional image, and the T1-weighted anatomical image was co-registered to the T2-weighted image. For one participant without a T2-weighted image, the T1-weighted image was co-registered directly to the mean functional image. The co-registered T1-weighted images were then bias-corrected and segmented using the unified segmentation approach (Ashburner & Friston, 2005) as implemented in SPM12.

Spatial normalization of the functional time series was performed using DARTEL (Ashburner, 2007). Forward deformation fields were estimated from each participant’s mean functional image to structural (T1-weighted) space and applied to the functional time series. A group-specific template and tissue probability maps were generated based on the full sample of available scans ($N = 131$). This template was subsequently registered to Montreal Neurological Institute (MNI) space using an affine transformation, and participant-specific deformation fields were derived. These deformation fields were used to normalize all functional and anatomical images into MNI space. During normalization, functional images were spatially smoothed with an isotropic Gaussian kernel of 4 mm full-width at half-maximum (FWHM).

##### *fMRI – first-level GLM*

To estimate neural responses associated with each stimulus, voxel-wise fMRI time series were modeled using a general linear model (GLM) implemented in SPM12. For each run of the pre- and post-dialogue sessions, the design matrix included 16 stimulus-related regressors, one for each Fribble, and an additional regressor modeling catch trials. Individual trials were modeled as boxcar functions time-locked to stimulus onset with a duration of 2 s and convolved with the canonical hemodynamic response function. To account for non-neuronal sources of variance, the GLM additionally included 27 nuisance regressors: the six rigid-body head-motion parameters, their temporal derivatives, the squared terms of both the motion parameters and their derivatives, and three compartment regressors capturing signal from white matter, cerebrospinal fluid, and out-of-brain regions. Model estimation was performed separately for each participant using a high-pass filter of 128 s and the FAST algorithm implemented in SPM12 to correct for temporal autocorrelation. This procedure yielded 64 participant-specific parameter estimate images of interest (16 Fribbles × 2 sessions × 2 runs), which were used in all subsequent analyses. Second-level GLM maps used as plausibility checks are shown in **Supplementary Figure 1**.

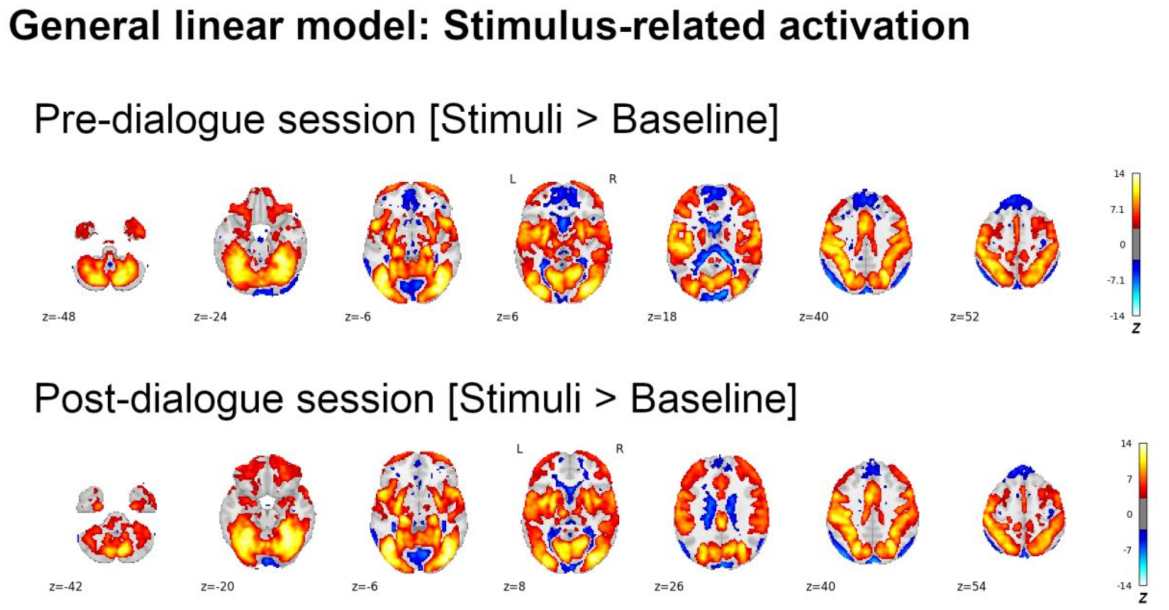


**Supplementary Figure 1.** Results of a second-level general linear model (GLM) analysis ($N = 112$) to localize neural responses to the novel visual objects (contrast: [Average over all Fribbles > Baseline]). Separate models were run for the pre- and the post-dialogue session. The maps are thresholded at $Z = 3.09$ for visualization purposes.

##### *fMRI – neural RDMs for IS-RSA*

To quantify the dissimilarity of participants’ neural representations of the Fribbles, we constructed neural RDMs using *NLtools* (version 0.4.7)(Chang et al., 2022), which builds on functions from *nilearn* (RRID:SCR_001362; version 0.9.2); and *scikit-learn* (RRID:SCR_002577; version 1.0.2), all implemented in *Python*. Voxel-wise stimulus-related activation patterns were extracted from the first-level beta images within each of the 210 cortical parcels defined by the Brainnetome Atlas (Fan et al., 2016). For each participant, stimulus-specific activation patterns were averaged across the two runs within each session (pre-dialogue session and post-dialogue session). For each parcel and session, a large neural RDM was then constructed by computing the correlation distance (1 − Pearson’s $r$) between all pairs of stimulus-specific activation patterns. Correlation distance is commonly used to quantify representational dissimilarity in multivariate brain activity patterns (Kriegeskorte et al., 2008; Nili et al., 2014). This yielded a neural RDM of size 1792 × 1792 (16 Fribbles × 112 participants) for each parcel and session, resulting in a total of 420 neural RDMs (210 parcels × 2 sessions). To serve as input for the IS-RSA, the large neural, Naming-based, and Features-based RDMs were each reduced to participant-by-participant RDMs (112 × 112) for the pre- and post-dialogue sessions. **Supplementary Figure 2** illustrates the reduction procedure.

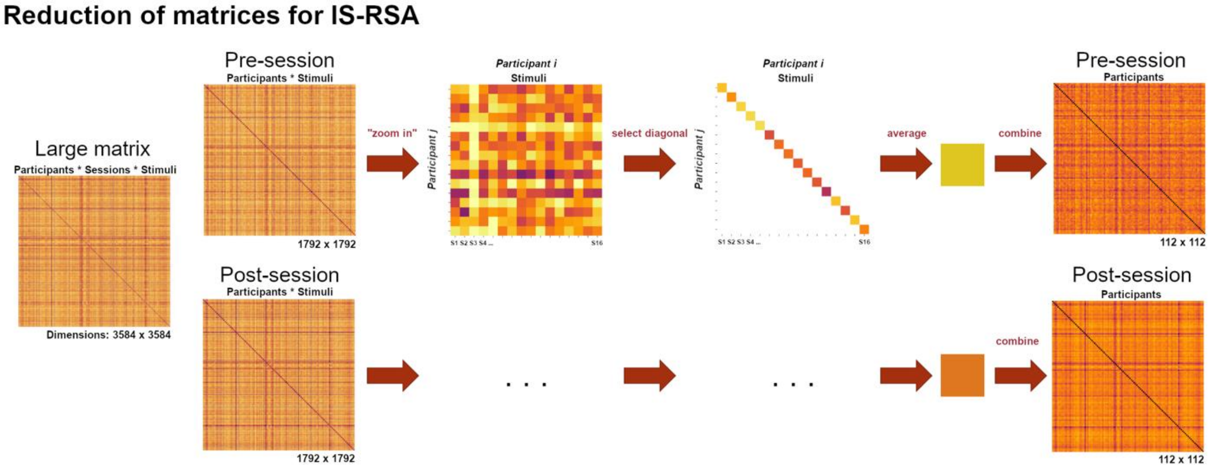


**Supplementary Figure 2.** Reduction of large distance matrices for inter-subject representational similarity analysis (IS-RSA). The procedure is illustrated using the conceptual (Features-based) Mahalanobis distance RDM. For each large RDM, within-subject distances were first removed (not shown). Next, distances between different stimuli (e.g., between Fribble #1 and Fribble #2) were discarded, retaining only distances comparing the same stimulus across different participants. This ensured that between-participant comparisons were restricted to identical stimuli. Finally, distances were averaged across the 16 stimuli for each participant pair, yielding a participant-by-participant RDM (112 × 112) that represented the average dissimilarity of participants’ conceptual stimulus representations. These reduced RDMs served as input for the IS-RSA.

##### *fMRI – IS-RSA*

We conducted an IS-RSA (Finn et al., 2020; Nummenmaa et al., 2012) using linear mixed-effects models in *R* (Chen et al., 2017; van Baar et al., 2021). Models were estimated using the *lme4* package, and model assumptions were assessed using diagnostic visualizations from the *performance* package (Lüdecke et al., 2021). The primary analysis tested whether pairwise differences in participants’ conceptual representations were associated with differences in their neural representations, and whether these associations changed from pre- to post-dialogue session, while controlling for pairwise differences in lexical representations.

For each parcel separately, linear mixed-effects models were fitted to vectorized and *z*-transformed participant-by-participant RDMs (upper and lower triangles, excluding the diagonal). Because full RDMs contain duplicated information, degrees of freedom were adjusted following the procedure described by Chen et al. (2017).

The full model specified neural representational distance between each pair of participants (*i*,*j*) as the dependent variable and included the following effects:

(1) a main effect of pairwise conceptual distance,
(2) a main effect of pairwise lexical distance,
(3) an interaction between pairwise conceptual distance and session (pre/post),
(4) an interaction between pairwise lexical distance and session,
(5) a random intercept for participant *i*,
(6) a random intercept for participant *j*,
(7) a nested random intercept for session within participant *i*,
(8) a nested random intercept for session within participant *j*.

All models additionally included a group-level intercept, which is not explicitly specified in *lme4*.

Statistical inference focused on the regression coefficient of the main effect of conceptual distance and its interaction with session. Inference was performed using one-sample *t*-tests against zero, with degrees of freedom adjusted to 6211, corresponding to the number of unique participant pairs (6216) minus the number of fixed effects in the model (five: intercept, two main effects, and two interaction terms) (Baek et al., 2022; Chen et al., 2017). Tests of main effects were one-sided, reflecting the hypothesis of positive associations between representational distances, whereas interaction effects were tested two-sided to capture both increases and decreases in association from pre- to post-dialogue session. Statistical significance was assessed at $\alpha = 0.05$, family-wise error-corrected across parcels.

For parcels showing a statistically significant interaction with session, separate models were fitted for the pre- and post-dialogue session data to facilitate interpretation. These session-specific models included pairwise neural distance as the dependent variable, explained by main effects of pairwise conceptual and lexical distances and random intercepts for both participants in each pair. Statistical inference for these models focused on the main effect of conceptual distance and was performed using one-sample *t*-tests against zero, with degrees of freedom adjusted to 6213 (6216 unique pairs minus three fixed effects: intercept and two main effects). Tests were one-sided, and statistical significance was assessed at $\alpha = 0.05$, family-wise error-corrected across parcels.

To control for potential confounding effects of similarity in participants’ age or sex on neural representational similarity, we additionally estimated models including these variables as covariates (see **Supplementary Figure 3**).

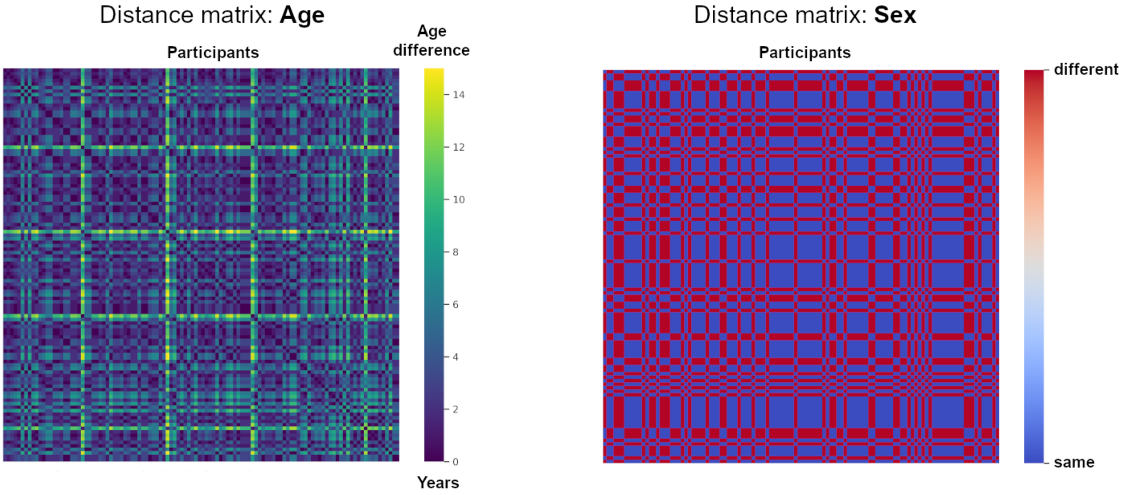



**Supplementary Figure 3.** Matrices used to control for potential effects of participant similarity in age and sex on neural representational similarity in the inter-subject representational similarity analysis (IS-RSA). The age distance matrix was computed as the pairwise absolute difference in age between participants. The sex distance matrix encoded whether participant pairs shared the same or different sex. Including these matrices as covariates had a negligible effect on the IS-RSA results.

### SI Results

#### *IS-RSA*

##### Main effects of conceptual distance

The IS-RSA revealed a significant main effect of pairwise conceptual distance on neural representational distance. Parcels showing this effect formed a distributed network including the ventromedial prefrontal cortex (vmPFC), right parahippocampal gyrus (PHG), right orbital gyrus, left middle temporal gyrus, and left anterior cingulate gyrus. Details on all parcels exhibiting a main effect of conceptual distance are listed in **Supplementary Table 2**.

**Supplementary Table 2.** Main effects of pairwise similarity in conceptual (Features-based) representations on neural representations in the IS-RSA. Parcels with statistically significant associations are ordered by $p$-value. Parcel numbers are given according to the Brainnetome atlas.

| Effect type | Regressor | Parcel number | Brain region | $ß_{STD}$ | $T$ | $p_{FWE}$ |
|---|---|---|---|---|---|---|
| Main | Conceptual distance | 42 | OrG, Right Orbital Gyrus<br>A14m, medial area 14 | 0.06 | 4.23 | .003 |
| Main | Conceptual distance | 187 | CG, Left [anterior] Cingulate Gyrus<br>A32sg, subgenual area 32 | 0.06 | 4.12 | .004 |
| Main | Conceptual distance | 50 | VmPFC, ventromedial prefrontal cortex<br>A13, area 13 | 0.06 | 4.08 | .005 |
| Main | Conceptual distance | 110 | PhG, Right Parahippocampal Gyrus<br>A35/36r, rostral area 35/36 | 0.06 | 4.07 | .005 |
| Main | Conceptual distance | 83 | MTG, Left Middle Temporal Gyrus<br>A21r, rostral area 21 | 0.05 | 3.55 | .04 |

Abbreviations: $ß_{STD}$ = Standardized beta coefficient; $p_{FWE}$ = family-wise error rate corrected $p$-value; $t$ = t statistic.

##### Interaction effects of session and conceptual distance

The IS-RSA revealed a significant interaction between pairwise conceptual distance and session (pre/post) in the vmPFC, a region that also exhibited a main effect of conceptual distance. Follow-up models fitted separately for the pre- and post-dialogue session showed that neural representational distance in the vmPFC was associated with pairwise conceptual distance prior to dialogue, but this association was no longer present after dialogue (**Figure 3B**).

Additional interaction effects were observed in the left PHG and the right postcentral gyrus (S1). In contrast to the vmPFC, these regions showed a stronger association between pairwise conceptual and neural distance in the post-dialogue session than in the pre-dialogue session. This pattern was confirmed by the corresponding session-specific models. However, in contrast to vmPFC, these brain regions did not show convergence that was specific to real-pairs (see below). Parcels exhibiting an interaction between conceptual distance and session are listed in **Supplementary Table 3**.

**Supplementary Table 3.** Interaction effects of pairwise similarity in conceptual-semantic (Features-based) representations and session (pre/post) in the IS-RSA. Parcels with statistically significant interactions are ordered by *p*-value. Parcel numbers are given according to the Brainnetome atlas.

| Effect type | Regressor | Parcel number | Brain region | $ß_{STD}$ | $t$ | $p_{FWE}$ | $p$ pre | $p$ post |
|---|---|---|---|---|---|---|---|---|
| Interaction | Conceptual distance | 50 | vmPFC, right ventromedial prefrontal cortex<br>A13, area 13 | -0.09 | -4.33 | 0.003 | < 0.001 | .97 |
| Interaction | Conceptual distance | 113 | PhG, Left Parahippocampal Gyrus<br>TL, area TL (lateral PPHC, posterior parahippocampal gyrus) | 0.08 | 4.19 | 0.006 | 0.82 | < .001 |
| Interaction | Conceptual distance | 156 | PoG, Right Postcentral Gyrus<br>A1/2/3ulhf, area 1/2/3 (upper limb, head and face region) | 0.06 | 3.74 | 0.04 | 0.97 | < .001 |

Abbreviations: $ß_{STD}$ = Standardized beta coefficient; $p_{FWE}$ = family-wise error rate corrected *p*-value; $t$ = t statistic.

##### Potential confounding effects of participant similarity in age and sex

To assess whether similarity in age or sex between participants could account for the observed IS-RSA effects, these variables were included as covariates of no interest in the models. The inclusion of age- and sex-similarity regressors did not alter the pattern of results, indicating that the reported IS-RSA effects were robust to these potential confounds.

#### *PHG and S1 do not show real-pair-specific neural convergence*

Analogous to the vmPFC convergence analysis, we conducted exploratory analyses for the PHG and S1 parcels, which showed stronger associations between pairwise conceptual and neural distance after than before dialogue, as indicated by a conceptual distance–session interaction. In contrast to vmPFC, however, neither region showed neural convergence specific to real-pairs. In PHG, neural distances did not change across sessions (main effect of session: $t(1735) = -0.32$, $p = .75$), and the pre–post difference in real-pairs did not differ from that observed in pseudo-pairs (permutation test; $p = .50$). In S1, neural distances increased from pre- to post-dialogue, indicating greater divergence of neural representations across participants (main effect of session: $t(1735) = 3.34$, $p < .001$). This increase was likewise not specific to real-pairs (permutation test: $p = .13$). **Supplementary Figure 4** visualizes the permutation-test results, showing that real-pair-specific neural convergence was observed only in vmPFC, but not in PHG or S1.

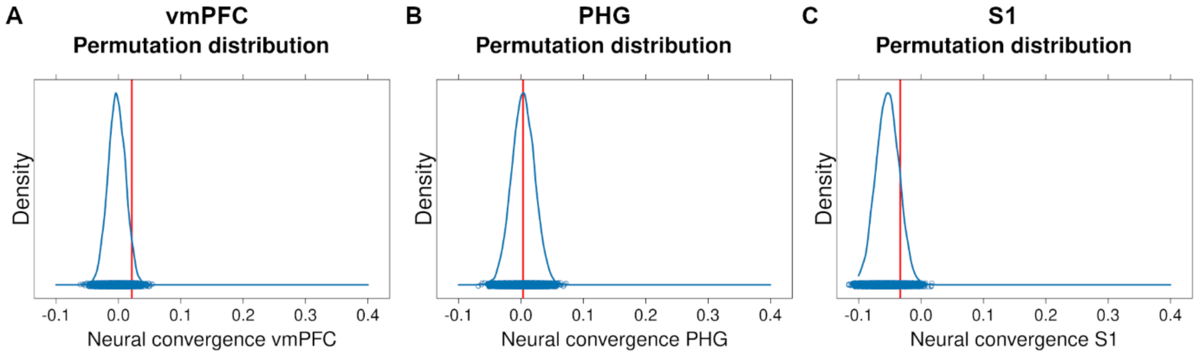


**Supplementary Figure 4**. Permutation tests of neural convergence. Convergence is reflected in positive pre-dialogue minus post-dialogue differences in neural representational distance. Null distributions were generated from all possible pseudo- and real-pairings for **(A)** ventromedial prefrontal cortex (vmPFC), **(B)** parahippocampal gyrus (PHG), and **(C)** postcentral gyrus (S1). Red lines indicate the observed convergence effect for the real-pairs. Real-pair-specific neural convergence was observed only in vmPFC, but not in PHG or S1.

##### *Reliability control analysis for vmPFC convergence*

To address the possibility that the observed neural convergence effect in the vmPFC was driven by noise arising from low reliability of voxel-wise activation patterns, we conducted a control analysis restricted to the 20% most reliable voxels within the parcel. Reliability was quantified using the intraclass correlation coefficient, ICC(3,1), computed with *PyReliMRI* (version 2.0.0)(Demidenko & Poldrack, 2023) in *Python*. The most reliable voxels were predominantly located in the dorsal portion of the vmPFC along the medial wall (**Supplementary Figure 5A**). This control analysis confirmed that the convergence effect was not attributable to low pattern reliability: when restricting the analysis to the most reliable voxels, the neural convergence effect was slightly larger than when including all voxels within the parcel (linear mixed-effects model – main effect of session: $t(1720) = -3.12$, $p = .002$; permutation test: $p = .03$; **Supplementary Figure 5B**).

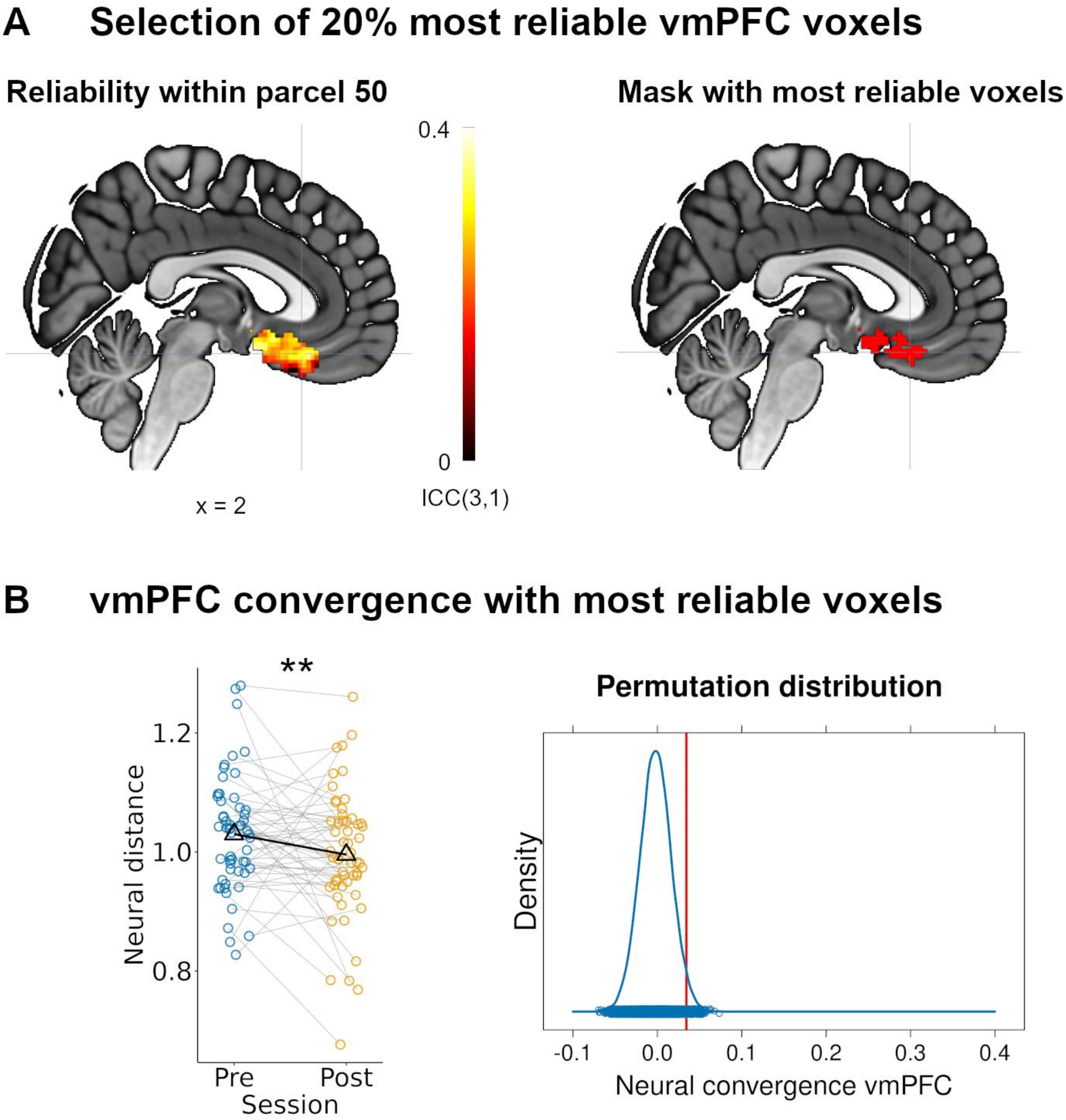


**Supplementary Figure 5.** Reanalysis of vmPFC convergence in real-pairs for the most reliable voxels within the parcel. **A)** The 20% most reliable voxels were predominantly located in the dorsal portion of the vmPFC along the medial wall. **B)** The control analysis confirmed that the convergence effect was not attributable to low pattern reliability: when restricting the analysis to the most reliable voxels, the neural convergence effect was slightly larger than when including all voxels within the parcel. For visualization, distances were averaged across the 16 novel objects, yielding one value per real-pair per session. ** $p < .01$

### Supplementary References


Ashburner, J. (2007). A fast diffeomorphic image registration algorithm. *NeuroImage*, *38*(1), 95–113. https://doi.org/10.1016/j.neuroimage.2007.07.007

Ashburner, J., & Friston, K. J. (2005). Unified segmentation. *NeuroImage*, *26*(3), 839–851. https://doi.org/10.1016/j.neuroimage.2005.02.018

Baek, E. C., Hyon, R., López, K., Finn, E. S., Porter, M. A., & Parkinson, C. (2022). In-degree centrality in a social network is linked to coordinated neural activity. *Nature Communications*, *13*(1), Article 1. https://doi.org/10.1038/s41467-022-28432-3

Barry, T. J., Griffith, J. W., De Rossi, S., & Hermans, D. (2014). Meet the Fribbles: Novel stimuli for use within behavioural research. *Frontiers in Psychology*, *5*. https://doi.org/10.3389/fpsyg.2014.00103

Binder, J. R., Conant, L. L., Humphries, C. J., Fernandino, L., Simons, S. B., Aguilar, M., & Desai, R. H. (2016). Toward a brain-based componential semantic representation. *Cognitive Neuropsychology*, *33*(3–4), 130–174. https://doi.org/10.1080/02643294.2016.1147426

Chang, L., Sam, Jolly, E., Cheong, J. H., Burnashev, A., Chen, A., Clark, M., Frey, S., & Fitzpatrick, P. (2022). *cosanlab/nltools: 0.4.7* [Computer software]. Zenodo. https://doi.org/10.5281/zenodo.7015135

Chen, G., Taylor, P. A., Shin, Y.-W., Reynolds, R. C., & Cox, R. W. (2017). Untangling the relatedness among correlations, Part II: Inter-subject correlation group analysis through linear mixed-effects modeling. *NeuroImage*, *147*, 825–840. https://doi.org/10.1016/j.neuroimage.2016.08.029

Demidenko, M. I., & Poldrack, R. A. (2023). *PyReliMRI: An Open-source Python tool for Estimates of Reliability in MRI Data* [Computer software]. Zenodo. https://doi.org/10.5281/zenodo.8387971

Eijk, L., Rasenberg, M., Arnese, F., Blokpoel, M., Dingemanse, M., Doeller, C. F., Ernestus, M., Holler, J., Milivojevic, B., Özyürek, A., Pouw, W., van Rooij, I., Schriefers, H., Toni, I., Trujillo, J., & Bögels, S. (2022). The CABB dataset: A multimodal corpus of communicative interactions for behavioural and neural analyses. *NeuroImage*, *264*, 119734. https://doi.org/10.1016/j.neuroimage.2022.119734

Finn, E. S., Glerean, E., Khojandi, A. Y., Nielson, D., Molfese, P. J., Handwerker, D. A., & Bandettini, P. A. (2020). Idiosynchrony: From shared responses to individual differences during naturalistic neuroimaging. *NeuroImage*, *215*, 116828. https://doi.org/10.1016/j.neuroimage.2020.116828

Jazayeri, M., & Ostojic, S. (2021). Interpreting neural computations by examining intrinsic and embedding dimensionality of neural activity. *Current Opinion in Neurobiology, Computational Neuroscience*, *70*, 113–120. https://doi.org/10.1016/j.conb.2021.08.002

Kriegeskorte, N., Mur, M., & Bandettini, P. A. (2008). Representational similarity analysis – connecting the branches of systems neuroscience. *Frontiers in Systems Neuroscience*, *2*, 4–4. https://doi.org/10.3389/neuro.06.004.2008

Lüdecke, D., Ben-Shachar, M. S., Patil, I., Waggoner, P., & Makowski, D. (2021). performance: An R Package for Assessment, Comparison and Testing of Statistical Models. *Journal of Open Source Software*, *6*(60), 3139. https://doi.org/10.21105/joss.03139

Mandera, P., Keuleers, E., & Brysbaert, M. (2017). Explaining human performance in psycholinguistic tasks with models of semantic similarity based on prediction and counting: A review and empirical validation. *Journal of Memory and Language*, *92*, 57–78. https://doi.org/10.1016/j.jml.2016.04.001

Mikolov, T., Chen, K., Corrado, G., & Dean, J. (2013). *Efficient Estimation of Word Representations in Vector Space* (arXiv:1301.3781). arXiv. https://doi.org/10.48550/arXiv.1301.3781

Mikolov, T., Sutskever, I., Chen, K., Corrado, G. S., & Dean, J. (2013). Distributed Representations of Words and Phrases and their Compositionality. *Advances in Neural Information Processing Systems*, *26*. https://proceedings.neurips.cc/paper/2013/hash/9aa42b31882ec039965f3c4923ce901b-Abstract.html

Nili, H., Wingfield, C., Walther, A., Su, L., Marslen-Wilson, W., & Kriegeskorte, N. (2014). A Toolbox for Representational Similarity Analysis. *PLOS Computational Biology*, *10*(4), e1003553. https://doi.org/10.1371/journal.pcbi.1003553

Nummenmaa, L., Glerean, E., Viinikainen, M., Jaaskelainen, I. P., Hari, R., & Sams, M. (2012). Emotions promote social interaction by synchronizing brain activity across individuals. *Proceedings of the National Academy of Sciences*, *109*(24), 9599–9604. https://doi.org/10.1073/pnas.1206095109

Uğurbil, K., Xu, J., Auerbach, E. J., Moeller, S., Vu, A. T., Duarte-Carvajalino, J. M., Lenglet, C., Wu, X., Schmitter, S., Van de Moortele, P. F., Strupp, J., Sapiro, G., De Martino, F., Wang, D., Harel, N., Garwood, M., Chen, L., Feinberg, D. A., Smith, S. M., … Yacoub, E. (2013). Pushing spatial and temporal resolution for functional and diffusion MRI in the Human Connectome Project. *NeuroImage, Mapping the Connectome*, *80*, 80–104. https://doi.org/10.1016/j.neuroimage.2013.05.012

van Baar, J. M., Halpern, D. J., & FeldmanHall, O. (2021). Intolerance of uncertainty modulates brain-to-brain synchrony during politically polarized perception. *Proceedings of the National Academy of Sciences*, *118*(20), e2022491118. https://doi.org/10.1073/pnas.2022491118

Zeman, D., Popel, M., Straka, M., Hajič, J., Nivre, J., Ginter, F., Luotolahti, J., Pyysalo, S., Petrov, S., Potthast, M., Tyers, F., Badmaeva, E., Gokirmak, M., Nedoluzhko, A., Cinková, S., Hajič jr., J., Hlaváčová, J., Kettnerová, V., Urešová, Z., … Li, J. (2017). CoNLL 2017 Shared Task: Multilingual Parsing from Raw Text to Universal Dependencies. *Proceedings of the CoNLL 2017 Shared Task: Multilingual Parsing from Raw Text to Universal Dependencies*, 1–19. https://doi.org/10.18653/v1/K17-3001
